# Conjugation machinery divergence defines F-like plasmid species

**DOI:** 10.64898/2026.12.02.770823

**Authors:** William Matlock, Gad Frankel, Samuel Lipworth, R. Craig MacLean, Adam J. Mulkern, Dorottya Nagy, Nicole Stoesser, Tom A. Williams

## Abstract

Conjugation mediates plasmid transfer between bacterial species, driving the horizontal spread of traits like antimicrobial resistance (AMR). Divergence in conjugation machinery might restrict access to the wider gene pool, thereby shaping plasmid diversity. We tested this by reconstructing the evolutionary history of F-like type IV secretion systems (T4SS_F_) in a collection of 1,690 Enterobacterales bloodstream infection isolates, identifying 993 T4SS_F_ among 4,190 plasmids. Phylogenetic reconciliation of 25 conjugative genes suggested that T4SS_F_ spread from *Escherichia* to *Klebsiella* repeatedly, but only one such transfer gave rise to a divergent lineage, which we termed the pKpQIL-like clade. This clade had a separate conjugative gene pool, with 82.2% of inferred gene transfers internal; every gene was a clade-specific allele. Consistent with this separation, the wider plasmid gene content tracked T4SS_F_ relatedness after accounting for host phylogeny (partial *R*^2^ = 0.483). The pKpQIL-like clade’s founding branch carried 78 inferred gene gains against 2 losses, suggesting that establishing in a new host genus demanded substantial adaptation. Its plasmids also carried 8.9-fold fewer length-adjusted AMR genes than the remainder. We propose that the conjugative protein TraN, which mediates recipient specificity, contributed to this separation. As the only carriers of the *Klebsiella*-specific variant, the clade had uniquely restricted its host range. Moreover, across 5,566 plasmids from public database sequences, we found that plasmid clusters nearly always carried a single TraN variant (homogeneity 0.997). We argue that conjugation machinery divergence delimits the units within which plasmids exchange genes, and that F-like plasmids speciated on establishing in *Klebsiella*.

## Introduction

Barriers to gene exchange promote and maintain bacterial species [1]. These might be genetic barriers, for example, lineages whose Type II restriction-modification systems share a target motif exchange more DNA than those whose systems differ [2], or ecological barriers, such as cohabitation in the same host increasing *Campylobacter* gene exchange six-fold [3]. Following acquisition, new genetic material is often purged, presumably by purifying selection, as in *Escherichia coli* [4]. Plasmids are key drivers of gene sharing between bacterial lineages, but the processes structuring gene exchange and diversification among plasmid lineages themselves remain less well understood. Plasmids are routinely classified by markers, such as replicon or relaxase families, or by whole-sequence similarity into groups such as plasmid taxonomic units [5]. Whether these groups represent distinct evolutionary lineages maintained by barriers to gene exchange is less clear. A parallel exists in viruses, where gene flow is partly structured by host range, since recombination requires co-infection [6]. For plasmids, the equivalent constraint is co-residence in the same host cell.

F-like plasmids successfully conjugate across diverse Enterobacterales genera under permissive experimental conditions [7, 8], yet their realised host ranges in natural populations are often narrower [9, 10]. Although transfer occurs across bacterial lineages, it is strongly biased towards kin [11]. Bacterial hosts also differ in their ability to acquire and maintain plasmids, in part because conjugation imposes fitness costs on both donor and recipient cells [12]. Realised host range therefore reflects not only the ability to transfer between hosts, but also the ability to establish and persist in them. One mechanism of host specificity is provided by TraN, a plasmid-encoded outer-membrane protein found within the F-like type IV secretion system (T4SS_F_; Figure 1a). TraN binds specific outer-membrane receptors on recipient cells to stabilise mating pairs and promote efficient DNA transfer. Variation in TraN determines which receptors are recognised, thereby influencing the bacterial lineages into which a plasmid can efficiently conjugate [7]. Under strong selection for cargo genes, however, these lineage boundaries can be overcome [13]. In a clinical context, the transfer of pKpQIL-like plasmids from their natural host *Klebsiella pneumoniae* into *Escherichia coli* was accompanied by the deletion of a Type I restriction-modification system, while retaining both the carbapenemase gene and T4SS_F_ [14]. Such observations capture plasmids moving between hosts over short timescales, but say little about how often these transfers establish lineages that persist on macroevolutionary timescales. Because recipient specificity governs which cells a plasmid can enter, it also governs which other plasmids it meets. The conjugation machinery is therefore a candidate barrier to exchange, and we hypothesise that the breakdown in genetic exchange and formation of distinct gene pools might be traced by its phylogeny.

**Figure 1:**
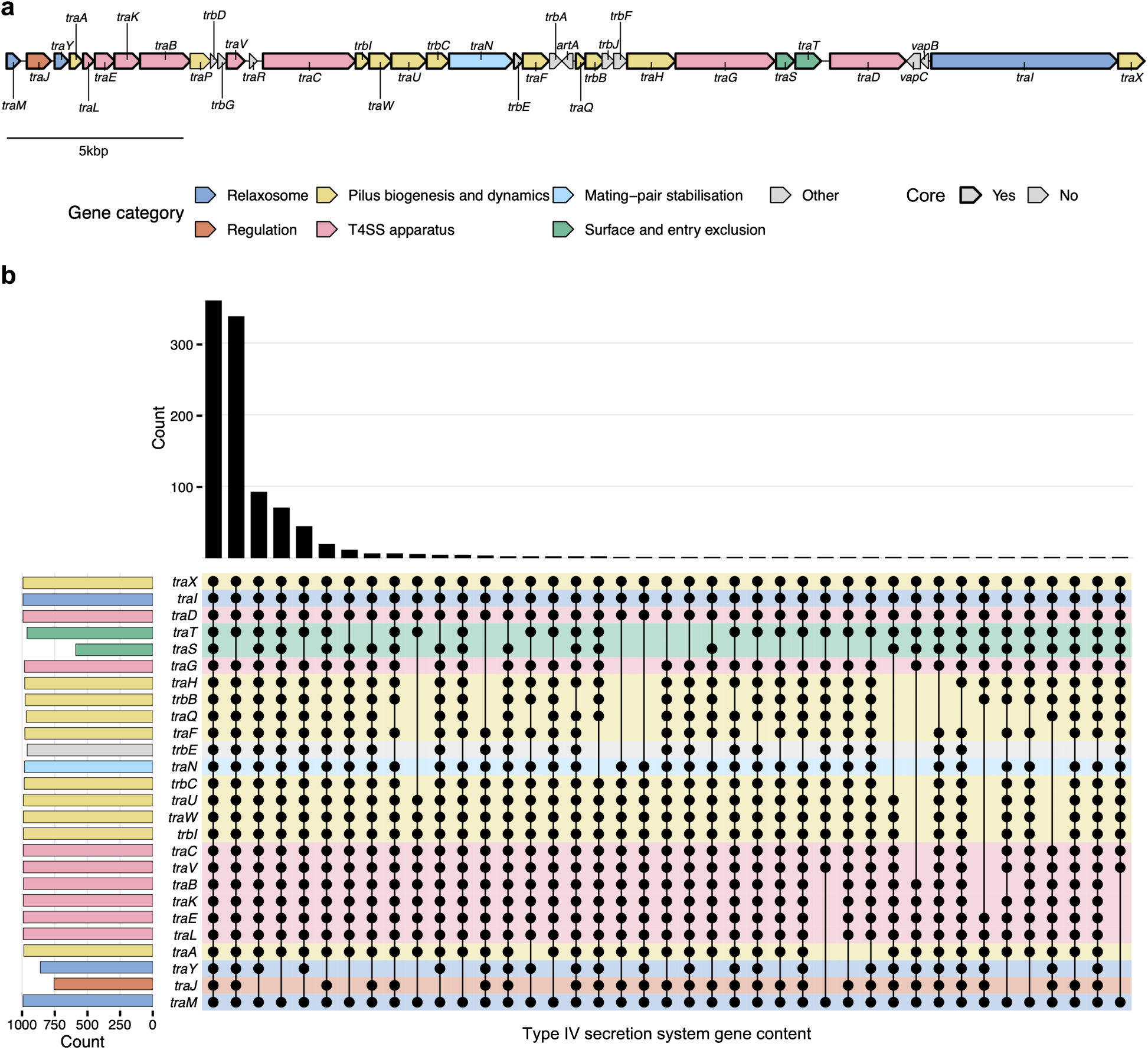
Conjugative gene content of F-like type IV secretion systems. (**a**) Representative F-like type IV secretion system (T4SS_F_) from the F plasmid (NC_002483.1), with the 26 genes shared by all four reference T4SS_F_ shown with a thicker black outline (core). Genes are coloured by functional group. (**b**) Combinations of conjugative gene presence and absence across the 993 T4SS_F_ identified from 1,690 circularised assemblies, each present as a single copy on a plasmid (see Methods). Filled points mark the genes present in each combination. Bars above the matrix give the number of T4SS_F_ sharing each combination; bars to the left give the total number carrying each gene, coloured by functional group as in (**a**).

Large genomic surveillance studies of plasmids implicated in clinical bloodstream infections (BSI) have identified a relatively small number of recurring groups, many of which are F-like, conjugative, and carry antimicrobial resistance (AMR) determinants [15, 16]. Although the key components and broad-scale diversity of the T4SS_F_ have been well characterised [17, 18, 19], its evolutionary relationship to the broader plasmid lineages in which it occurs is less well understood. Recent analyses identified a large relaxase (*traI*) lineage containing F, pKpQIL, pSLT, R100, and other well-studied F-like plasmids [18]. Here, we reconstruct the evolutionary history of the T4SS_F_ in a large, contemporaneous collection of plasmids from clinical BSI Enterobacterales, using phylogenetic reconciliation to separate vertical inheritance from transfer and so to quantify gene flow between lineages. We show that transfer into *Klebsiella* arose repeatedly, but only one such lineage had a restricted gene pool, within which the conjugation machinery diverged and TraN switched host receptor specificity. We argue this is a plasmid speciation event.

## Methods

### Genome assembly collection

The complete protocol for isolate sampling, DNA extraction and sequencing, and genome assembly, has been previously described [20]. Briefly, the NEKSUS study targeted consecutive, unselected *E. coli* and *K. pneumoniae* bloodstream infection isolates from ten NHS microbiology laboratories across all seven NHS England administrative regions between October 2023 and March 2024, with repeat isolates from the same patient and species within 14 days excluded. DNA was sequenced using Oxford Nanopore long-read sequencing, assembled by consensus, then long-read polished. We retrieved all 1,690 fully circularised assemblies.

### Taxonomic classification and chromosomal phylogeny

We processed all 1,690 chromosomes using GTDB-Tk (v. 2.7.2 with reference data v. r232; `classify_wf` mode with `--place_species`) [21]. This provided species-level typing and placed each query genome within the reference phylogenetic tree. We subsequently downloaded the tree, and pruned it to the relevant tips. We noted that 94/1,690 and 6/1,690 chromosomes were classified as “ECMA0423 sp047199055” and “G047199095 sp047199095”, respectively. Both are closely related to *E. coli* but share *<*95% average nucleotide identity (ANI), so were classified separately as *Escherichia* spp. The remainder of chromosomes had conventional species classifications. Sequence type designations for *E. coli* and *K. pneumoniae* were determined with mlst (v. 2.35.0; either `--scheme ecoli_achtman_4` or `--scheme klebsiella`) [22, 23].

### Plasmid annotation

We predicted the incompatibility types of all 4,190 circular contigs under 500 kbp using ABRicate (v. 1.4.0; default parameters) with the PlasmidFinder database (v. 2026-Apr-3). We annotated the same set of contigs for antimicrobial resistance genes using AMRFinderPlus (v. 4.2.7 with database v. 2026-08-07.1; `--plus`).

### T4SS_F_ sequence dataset curation

First, we annotated all 4,190 circular contigs under 500 kbp with Bakta (v. 1.12.0 with full database v. 6.0 and AMRFinderPlus v. 2026-01-21.1; `--replicons p c`; see `runBakta.sh`), then further annotated the predicted protein sequences with CONJScan (v. 2.1.0 via MacSyFinder v. 2.1.6; `--models CONJScan/Plasmids` all `--db-type ordered_replicon --replicon-topology circular`; see `runCONJScan.sh`) [24, 19, 25]. Candidate T4SS_F_ were identified by the CONJScan `T4SS_typeF` designation, and we filtered out any contigs carrying multiple T4SS_F_. This step left 1,224 candidate T4SS_F_.

To define a comparable set of conjugative genes, we took the NCBI GenBank records of the reference plasmids F (`NC_002483.1`; *Escherichia coli*), pKpQIL (`NC_014016.1`; *Klebsiella pneumoniae*), pSLT (`NC_003277.2`; *Salmonella enterica*), and R100 (`NC_002134.1`; *Shigella flexneri*, which we note would be *Escherichia* spp. under the GTDB taxonomy), and intersected their annotated coding sequences between *traM* and *traX* inclusive. This gave a core set of 26 genes: *traA*, *traB*, *traC*, *traD*, *traE*, *traF*, *traG*, *traH*, *traI*, *traJ*, *traK*, *traL*, *traM*, *traN*, *traQ*, *traS*, *traT*, *traU*, *traV*, *traW*, *traX*, *traY*, *trbB*, *trbC*, *trbE*, and *trbI*, which included all the genes essential for conjugation [18]. An example T4SS_F_ is shown in Figure 1a.

Since *traM* and *traX* were the first and last genes of the core set, we used them to delimit each candidate T4SS_F_, requiring both to be annotated on the same strand. We then filtered by the distance between *traM* and *traX* inclusive. The four reference T4SS_F_ had distances of 32,231 bp (F), 34,158 bp (pKpQIL), 32,287 bp (pSLT), and 33,613 bp (R100). Based on these values, we retained T4SS_F_ with distances between 10 kbp and 50 kbp (approximately *±*20 kbp), allowing substantial insertions and deletions relative to the reference plasmids. The final sample comprised 993 non-reference T4SS_F_, with distances ranging from 19,213 bp to 45,586 bp (median 33,566 bp).

### Phylogenetic reconciliation analyses

Annotation completeness was not uniform across hosts, so requiring all 26 core genes would have acted as a host filter rather than a completeness filter (Supplementary Table 1). We therefore took the largest locus set that retained at least 50 T4SS_F_ from each of the two focal host genera, *Escherichia* and *Klebsiella*, scanning every subset obtained by successively excluding core genes. The chosen subset excluded only *traJ*, retaining 451 T4SS_F_, representing 395 *Escherichia*-associated and 56 *Klebsiella*-associated, with none from other Enterobacterales genera. *traJ* carries a divergent C-terminal region that may make it difficult to annotate [26], and variable conjugative genes are prone to being missed in general [17].

We then deduplicated identical T4SS_F_ sequence profiles. Of the 451 profiles, 390 were unique and the remaining 61 fell into 20 groups sharing an identical 25-gene sequence. Of these groups, 3/20 spanned more than one host species, and only 1/20 crossed a genus boundary. We retained one profile per group, prioritising reference and non-*Escherichia* T4SS_F_ and selecting at random among the remaining equivalent T4SS_F_; no reference shared a sequence with a NEKSUS profile. This yielded 410 unique, non-reference plasmid T4SS_F_ sourced from 399 distinct isolates.

For the phylogenetic reconciliation analysis, to mitigate *Escherichia* sampling bias while preserving taxonomic diversity, we constructed a final 200-T4SS_F_ dataset comprising the four reference T4SS_F_, all 52 *Klebsiella*-associated T4SS_F_, and a random subsample of 144 *Escherichia*-associated T4SS_F_. Reducing the sample size also enabled a more reliable search of tree space. Given the limited phylogenetic signal in short gene alignments and the super-exponential expansion of tree space with increasing taxa, prioritising thorough exploration of topology space over sample size yields a more robust inference.

We then aligned each gene family with MAFFT (v. 7.526; `--localpair --maxiterate 1000`) and PAL2NAL (v. 14; `-codontable 11`), then trimmed alignments with ClipKIT (v. 2.12.0; default parameters) [27, 28, 29]. To ensure PAL2NAL ran, internal stop codons (`*`) were replaced with the ambiguous character `X`, which affected the R100 *traN* annotation alone. Identical sequences were collapsed within each gene alignment prior to phylogenetic inference. Starting gene trees were inferred using IQ-TREE (v. 3.1.2) under a GTR+Γ(4) substitution model (`-m GTR+G4`) and otherwise default parameters [30]. These were provided to MrBayes (v. 3.2.7 with BEAGLE v. 3.1.2), also under a GTR+Γ(4) substitution model (`nst = 6`, `rates = gamma`) [31, 32]. For each gene, two independent Markov chain Monte Carlo (MCMC) runs (`nruns = 2`) were performed, each consisting of four chains (`nchains = 4`; one cold and three heated), until the average standard deviation of split frequencies (ASDSF) reached 0.01 (`stoprule=yes, stopval=0.01`), subject to a maximum of 5 million generations. Trees and model parameters were sampled every 1,000 generations (`samplefreq = 1000`) and convergence diagnostics were evaluated every 10,000 generations (`diagnfreq = 10000`). Chain heating used a temperature parameter of 0.05 (`temp = 0.05`), with two swap attempts per cycle (`nswaps = 2`) and a swap frequency of one (`swapfreq = 1`).

Convergence between independent runs was assessed using the average standard deviation of split frequencies (ASDSF), which measures disagreement in posterior bipartition frequencies, and the potential scale reduction factor (PSRF), which approaches 1.0 as between-run variance converges. All but four gene families (*traB*, *traC*, *traI* and *traV*) reached the predefined ASDSF stopping criterion of 0.01 within 5 million generations, and mean PSRF values were close to 1.00 across all genes (range 0.999–1.011). Among bipartitions occurring at a frequency of at least 0.10 in one or more runs, 21 of 25 genes had no split with an inter-run standard deviation greater than 0.10; some topological uncertainty was found for *traB*, *traC*, *traI* and *traV* (Supplementary Table 2). We nonetheless retained posterior tree distributions for all genes, and propagated the uncertainty to the phylogenetic reconciliation.

Following completion, the first 25% of sampled trees were discarded as burn-in, and 500 random post-burn-in trees were retained per gene for AleRax [33]. Identical sequences were re-expanded as randomly resolved zero-length subtrees to restore the original taxon set, reflecting the absence of phylogenetic information among identical sequences. These posterior tree distributions were analysed with AleRax (v. 1.4.0; `-s MiniNJ --species-tree-search HYBRID --gene-tree-samples 100 --model-parametrization PER-FAMILY`) to generate the reconciled phylogeny.

The root was well supported. Resampling estimated log-likelihood (RELL) bootstrapping across the 25 gene families resolved the exact branch in 968/1,000 replicates, and only 6 branches were selected in any replicate at all. Every replicate placed the root within three branches of the maximum-likelihood position.

To estimate branch lengths, we used IQ-TREE (v. 3.1.2) on a concatenation of all 25 gene alignments across the 200 T4SS_F_, enforcing the fixed AleRax topology (-te) and applying partition model selection with merging (`-p -m MFP+MERGE`). The resulting phylogeny was re-rooted to the AleRax root using gotree (v. 0.5.1; reroot outgroup mode with `--strict`) [34].

### Sensitivity of the T4SS_F_ phylogeny to gene-content curation

Requiring a complete 25-gene complement excluded T4SS_F_ unevenly across hosts, so we repeated the phylogenetic inference with the gene-content requirement removed. We took all 26 core genes and assembled a ragged supermatrix in which every T4SS_F_ contributed whichever of those loci Bakta or CONJScan had annotated. Every T4SS_F_ carried at least 14 of the 26, and mean occupancy was 96.3% (25/26). The resulting dataset therefore comprised all 997 T4SS_F_ (the 451 non-reference T4SS_F_ that satisfied the 25-gene requirement, a further 542 that did not, and the four reference T4SS_F_). The number of T4SS_F_ contributing each locus ranged from 593 (*traS*) to 997 (*traD*, *traI*, *traM* and *traX*). As in the primary analysis, the internal stop codon of the R100 *traN* annotation was replaced with the ambiguous character X; no other sequence required modification.

Each locus was aligned independently with MAFFT (v. 7.526; `--localpair --maxiterate 1000`) and PAL2NAL (v. 14; `-codontable 11`), then trimmed with ClipKIT (v. 2.12.0; default parameters) [27, 28, 29]. We then inferred a single partitioned maximum-likelihood phylogeny with IQ-TREE (v. 3.1.2; `-p`), supplying each trimmed locus alignment as its own partition so that the taxon set of each partition was the set of T4SS_F_ carrying that locus, and a locus absent from a T4SS_F_ entered the analysis as missing data rather than excluding that T4SS_F_ [30]. We applied a GTR+Γ(4) substitution model to each partition, matching the gene trees of the primary analysis, and assessed support with 1,000 ultrafast bootstrap replicates (`-B 1000`).

### Testing the association between T4SS_F_ relatedness, host chromosome relatedness, and plasmid gene-content distance

We tested associations between T4SS_F_ relatedness, host chromosome relatedness, and broader plasmid genetic structure using the 196 non-reference T4SS_F_ from the AleRax sample. We calculated pairwise T4SS_F_ phylogenetic distances from the IQ-TREE analysis of the concatenated alignment using the fixed AleRax topology, host chromosome phylogenetic distances from the pruned GTDB-Tk tree, and Jaccard distances between plasmids based on presence or absence of non-T4SS_F_ gene clusters.

Bakta-predicted gene annotations were clustered with Panaroo (v. 1.8.0; `--clean-mode sensitive --remove-invalid-genes --aligner famsa`) [35], which uses syntenic context from a pangenome graph to merge fragmented annotations, separate divergent gene copies, and flag pseudogenes, length outliers and premature stop codons. Panaroo was run on the complete annotations, so we excluded any cluster containing one or more of the 25 conjugative loci used in the phylogenetic reconciliation, leaving 2,882 non-T4SS_F_ gene clusters.

We quantified marginal associations by fitting linear models to rank-transformed pairwise distances. Conditional associations were then tested using a Freedman–Lane multiple regression quadratic assignment procedure (MRQAP) [36]. This approach accounts for the fact that each T4SS is involved in many pairwise comparisons, so these comparisons are not independent of one another. Rank transformation also reduces the influence of extreme distances, while the permutation procedure provides significance tests that preserve the pairwise structure of the data.

For T4SS_F_ structure, the reduced model was *T ∼ P* and the full model was *T ∼ P* +*H*, where *T* is T4SS_F_ phylogenetic distance, *P* is non-T4SS_F_ plasmid gene-content distance, and *H* is host chromosome phylogenetic distance. For plasmid gene-content structure, the corresponding models were *P ∼ H* and *P ∼ H* + *T*. All variables were rank transformed before fitting. For each conditional test, residuals from the reduced model were permuted by simultaneous row and column permutation of the T4SS_F_ labels, preserving the dyadic structure of the data, and the partial *t*-statistic for the focal predictor was recalculated. Significance was assessed using a two-sided permutation test with 1,000 permutations.

### T4SS_F_ gene exchange analyses

We classified each inferred transfer from the AleRax output by whether its donor and receiver nodes both lay within the pKpQIL-like clade, one lay within and one outside, or both lay outside, taking clade membership as the clade root and all its descendant tips and internal nodes. Since AleRax reported expected transfer counts averaged over the sampled reconciliations, counts were summed across donor–receiver pairs. To account for the differing number of node pairs available in each category, we compared each category’s share of inferred transfers with its share of all ordered node pairs in the phylogeny.

### Quantifying plasmid-gene turnover on the T4SS_F_ phylogeny

We first restricted the analysis to the 196/200 non-reference T4SS_F_ sampled from *Escherichia* and *Klebsiella*. We pruned the rooted IQ-TREE phylogeny to these T4SS_F_ and identified 2,882 non-T4SS_F_ gene clusters, none of which was present in all plasmids. We then reconstructed ancestral host states (*Escherichia* or *Klebsiella*) and gene presence or absence using the same approach. For each character, we fitted an asymmetric two-state continuous-time Markov model in corHMM (v. 2.8), allowing independent transition rates between states [37]. Models were fitted from 10 starting points, and ancestral states were inferred jointly for the internal nodes.

### Testing plasmid antimicrobial resistance gene carriage by T4SS_F_ phylogenetic context

Again, we first restricted the analysis to the 196/200 non-reference T4SS_F_ sampled from *Escherichia* and *Klebsiella*, but then also excluded the intermediate T4SS_F_ on the backbone ancestral to the pKpQIL-like clade, to leave 195 T4SS_F_. Each was assigned to one of two groups, (i) the 46 T4SS_F_ of the pKpQIL-like clade, and (ii) the remaining 149. We did not treat host genus as a covariate, since no *Escherichia*-associated T4SS_F_ fell within the clade and only 5 *Klebsiella*-associated T4SS_F_ fell outside it, leaving clade membership and host genus nearly collinear. AMR determinants were taken from the AMRFinderPlus annotations described above, restricted to elements designated `AMR`, and counted per plasmid as distinct genes. The *β*-lactamase subset was identified by the reported element class `BETA-LACTAM`.

We modelled AMR gene counts per plasmid as a function of group with log(plasmid length) as a covariate. We assessed overdispersion from the dispersion parameter of negative binomial fits. AMR gene counts were overdispersed (*θ* = 0.89, SE 0.18), so we reported negative binomial estimates, whereas *β*-lactamase counts showed no evidence of overdispersion (*θ* = 7,103, SE 64,771; iteration limit reached), so we reported a Poisson model. Plasmid length was included as a free covariate rather than as a rate offset because the fitted scaling exponent was substantially greater than one, indicating that AMR gene counts increased super-linearly with length. We reported rate ratios relative to the pKpQIL-like clade with 95% confidence intervals obtained by profile likelihood.

### TraN and host receptor analyses

TraN mediates mating-pair stabilisation by binding an outer-membrane protein on the recipient cell. Its variants bind distinct receptors, as TraN*α* (pSLT, R100-1) binds OmpW, TraN*β* (pKpQIL) binds OmpK36, and TraN*γ* (F) binds OmpA [7]. We also note that Low *et al* characterised R100-1, a derepressed derivative of R100 that differs in *finO* rather than *traN*, so we treated R100 as a TraN*α* reference.

We typed each of the 200 T4SS_F_ using the *traN* MrBayes consensus tree. For each tip we computed patristic distances to the four reference tips, took the smallest distance to each variant group, and assigned the tip to the nearest group. As a confidence measure we recorded the margin, the difference between the smallest and second-smallest distance across groups rather than across individual references, since pSLT and R100 both represented TraN*α*. The TraN*β* reference was well separated from the others (patristic distance 1.145–1.343 substitutions per site), whereas the TraN*α* and TraN*γ* references were closer together (0.440–0.584), so assignments distinguishing those two groups rested on smaller differences.

For host receptors, we assembled a reference set of 13 outer-membrane protein sequences from *E. coli* K-12 MG1655 (NCBI accession U00096.3) and *K. pneumoniae* ATCC 43816 KPPR1 (CP009208.1). Five were the candidate receptors themselves, OmpA and OmpW from each genus and *Klebsiella* OmpK36. These five sequences resolve to four receptors, since the two OmpW orthologues were treated as a single target whereas OmpA specificity is allele-level and was kept separate by genus. The remaining eight were included only as competitors, so that each chromosomal locus would be assigned by competition among references rather than by distance to a single supplied sequence (*E. coli* OmpF and OmpC, the OmpN and PhoE paralogues of both genera, and two further unassigned *K. pneumoniae* porins of the OmpC family). OmpF is the receptor for TraN*δ*, which has no representative among the four reference T4SS_F_, so it was not a candidate here and instead absorbed loci that would otherwise have been assigned to one. We did not treat *E. coli* OmpC as a TraN*β* receptor, since although OmpC is the orthologue of OmpK36, TraN*β* has not been shown to use it, and TraN*β* T4SS_F_ transfer poorly into wild-type *E. coli*, which carries OmpC [7].

We searched all 1,690 chromosomes with tblastn (BLAST+ v. 2.17.0+; -db_gencode 11 -evalue 1e-20 -seg no) [38]. Overlapping hits were merged into loci, each locus was assigned to the reference with the highest bitscore, and a receptor was recorded as present where the assigned reference covered at least 80% of its length and at least 80% amino-acid identity. The competitor references took 11,142 of the 15,681 assigned loci. Four expected receptors were not recovered across three hosts, all *Escherichia*. OmpA was undetected in three, and in one of those the OmpW hit covered only 19% of the reference length, below our threshold. These were likely due to misassembly.

### Global plasmid TraN variant assignment and clustering

We first retrieved 72,556 plasmid sequences and associated metadata from PLSDB (v. 2024_05_31_v2), then screened them using `tblastn` (BLAST+ v. 2.17.0+; `-db_gencode 11 -evalue 1e-20 -seg no`), with the TraN protein sequences from F (TraN*γ*), pKpQIL (TraN*β*), pSLT (TraN*α*), and R100 (TraN*α*) as queries [39, 38]. Overlapping hits on the same plasmid were merged into loci, and each locus was assigned to the reference with the highest bit score. A TraN hit was retained where the selected alignment covered at least 80% of the reference protein and at least 80% amino-acid identity. We retained only plasmids with a single distinct TraN hit locus and metadata indicating circular topology. In total, we identified 5,906 plasmids with at least one hit, then excluded 159 due to multiple hits, and 181 due to non-circular topology. This left 5,566 plasmids, which we processed using pling (v. 3.0.3; default parameters) [40].

## Results

### A dataset of F-like type IV secretion systems from clinical bloodstream infection Enterobacterales plasmids

We first retrieved 1,690 fully circularised assemblies from clinical BSI Enterobacterales isolates. These were collected during a six-month national survey across all seven NHS England regions, targeting all *E. coli* and *K. pneumoniae* without screening for resistance. This provided an unselected snapshot of plasmid diversity associated with these species in clinical BSI.

We defined T4SS_F_ relative to four well-characterised reference plasmids: F, pKpQIL, pSLT, and R100, canonically from *E. coli*, *K. pneumoniae*, *S. enterica*, and *S. flexneri*, respectively. We used their shared 26 conjugative genes as the template for dataset curation. A representative T4SS_F_, spanning *traM* to *traX* in the canonical F plasmid, is shown in Figure 1a. Taking 4,190 plasmids from the assemblies, we identified 993 T4SS_F_. All were present as a single copy on a plasmid. These were predominantly associated with *Escherichia* spp. (810/993) and *Klebsiella* spp. (182/993), with one from *Citrobacter freundii*, and were distributed across 912 bacterial hosts. Multilocus sequence typing resolved 728/750 of the *Escherichia*-associated hosts and 123/161 of the *Klebsiella*-associated hosts, which spanned 132 and 81 sequence types respectively. The *Escherichia*-associated hosts were dominated by ST131 (148/728, 20.3%), ST73 (98/728, 13.5%) and ST69 (78/728, 10.7%), whereas no *Klebsiella* sequence type exceeded 7/123 (5.7%). In total, 79 and 1 hosts carried two and three T4SS_F_, respectively. Of the T4SS_F_-associated plasmids with at least one replicon annotation, nearly 100% (957/961) carried an F-like replicon, and of all T4SS_F_-associated plasmids, 34.4% (342/993) encoded at least one *β*-lactamase.

Annotation of the 26 reference conjugative genes varied substantially across the 993 T4SS_F_ (Figure 1b). The complete complement was carried by 42.2% (342/810) of *Escherichia*-associated T4SS_F_, against 9.3% (17/182) of *Klebsiella*-associated T4SS_F_ (Supplementary Table 1). This imbalance was primarily driven by *traJ*, absent from only 13.2% (107/810) of *Escherichia*-associated T4SS_F_ but 72.0% (131/182) of *Klebsiella*-associated T4SS_F_. The single *Citrobacter freundii* T4SS_F_ lacked only *traS*. Such absences may reflect genuine loss or annotation error [19, 41].

### F-like type IV secretion systems associated with *Klebsiella* repeatedly but diverged only once

We next reconstructed the evolutionary history of the T4SS_F_. Since 80 isolates contained multiple T4SS_F_, exchange of conjugative genes between co-residents was possible. We therefore used phylogenetic reconciliation to distinguish vertical inheritance from transfer between T4SS_F_ lineages, and to infer the root.

Reconciliation explains the history of each gene family in terms of duplication, transfer and loss along the species tree, so a gene absent from a T4SS_F_ is accounted for by loss on the branch leading to it. An annotation error would therefore be scored as a loss, and impact the estimated transfer rates. Therefore, we analysed only T4SS_F_ carrying an identical gene complement. Given the host-structured variation above, we took the largest such complement that retained at least 50 T4SS_F_ from each of *Escherichia* and *Klebsiella*, rather than requiring all 26 genes. This excluded *traJ* alone and yielded 451 T4SS_F_, reducing to 410 after collapsing identical sequence profiles. From these we sampled 200 for reconciliation: the four references (F, pKpQIL, pSLT, and R100), all 52 *Klebsiella*-associated T4SS_F_, and 144 *Escherichia*-associated T4SS_F_ at random. This approach retained both host genera and kept the tree-space search tractable.

We found that 46 non-reference *Klebsiella*-associated T4SS_F_ fell within a single derived lineage also containing pKpQIL, which we termed the pKpQIL-like clade (Figures 2a–b). Every member of the clade was *Klebsiella*-associated. Branch lengths inferred on the fixed topology separated the clade from the remainder of the phylogeny by a long backbone, along which pSLT and then a single *Klebsiella*-associated intermediate, I1, branched successively. The remaining 5 *Klebsiella*-associated T4SS_F_ were scattered among otherwise *Escherichia*-associated lineages. *Klebsiella* association was therefore not confined to one T4SS_F_ lineage, but only one such lineage was deeply divergent.

**Figure 2:**
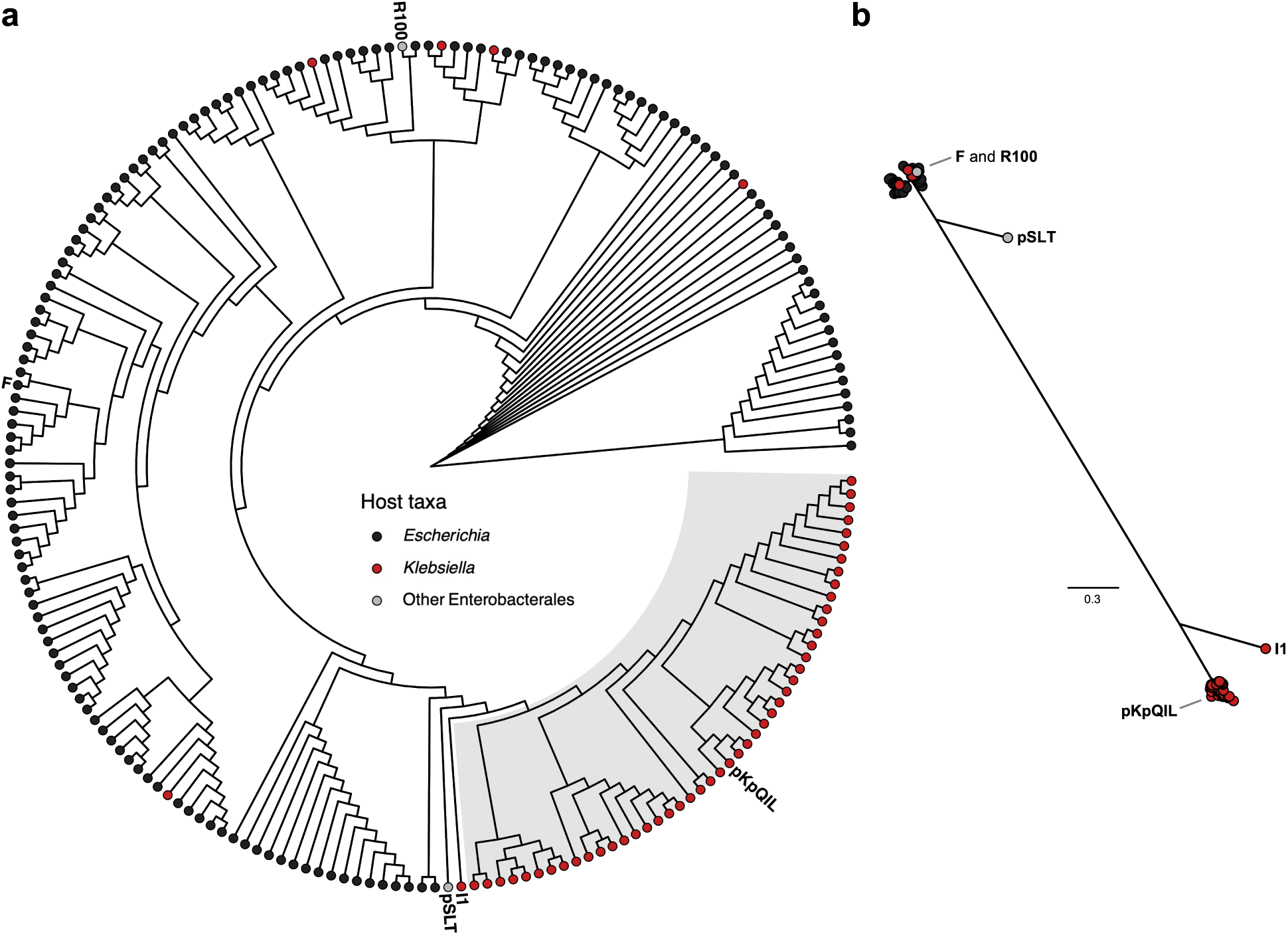
Evolutionary history of the F-like type IV secretion system. (**a**) Phylogenetic reconciliation of 200 T4SS_F_, comprising 196 T4SS_F_ from the NEKSUS study and 4 reference plasmids (F, pKpQIL, pSLT, and R100). These and the intermediate I1 are labelled at the tips. The rooted cladogram shows inferred evolutionary relationships among T4SS_F_ lineages, with tips coloured by host genus. The shaded area marks the pKpQIL-like clade, where most *Klebsiella*-associated T4SS_F_ concentrated. (**b**) Branch lengths inferred on the fixed phylogenetic reconciliation topology. The scale bar is in the number of substitutions per site.

Within the pKpQIL-like clade, the 37/46 whose host had a resolved sequence type spanned 34 types, the most frequent accounting for 5.4% (2/37), against 53 types among the 142 resolved T4SS_F_ elsewhere, where the most frequent accounted for 19.7% (28/142). The clade was therefore spread across proportionally more host backgrounds than the T4SS_F_ it diverged from (0.92 types per typed system against 0.37), and so was distributed across the *Klebsiella* population rather than carried by a single clonal expansion.

As a sensitivity analysis, we repeated the phylogenetic inference without the gene-content requirement, allowing each of the 993 non-reference T4SS_F_ to contribute any of the 26 conjugative genes they were annotated for. Each system carried at least 14 genes, with median occupancy of 25. We inferred a partitioned maximum-likelihood phylogeny, treating each gene as a separate partition and absence as missing data. Unlike reconciliation, this approach imposed a single topology across genes and could not distinguish vertical inheritance from transfer; systems with fewer annotated genes were supported by less sequence. We therefore used it to assess the effect of gene-content filtering rather than as an alternative evolutionary reconstruction. The resulting topology was concordant with the reconciliation, also consistent with a single major expansion into *Klebsiella* (Supplementary Figure 1).

### Conjugative gene exchange was concentrated within the pKpQIL-like clade and depleted across its boundary

The phylogenetic reconciliation also allowed us to test whether the pKpQIL-like clade ceased to exchange conjugative genes with its relatives. Transfers were inferred between all nodes of the phylogeny, and we classified each by whether both nodes lay within the pKpQIL-like clade, both lay outside, or one lay either side; we refer to the last case as crossing the clade boundary. Across the 25 genes, sampled reconciliations inferred a mean of 366 transfers within the clade against 79 crossing its boundary, meaning 82.2% of transfers involving the clade occurred within it. This exceeded expectations from the pairs available, since within-clade pairs accounted for 5.4% (8,556/158,802) of all ordered pairs but 18.3% (366/2,003) of all inferred transfers, a 3.4-fold enrichment, whereas pairs crossing the boundary accounted for 35.8% (56,916/158,802) of pairs but only 4.0% (79/2,003) of transfers, a 9.0-fold depletion. The pattern was consistent across the T4SS_F_, with the proportion of transfers occurring within the clade ranging from 65.7% for *traS* to 93.9% for *traU* (median 83.8%).

### The pKpQIL-like clade carried distinctive conjugative-gene alleles with large in-frame insertions and deletions

If exchange across the clade boundary was reduced, its conjugative genes should have diverged in sequence. We found that relative to the F plasmid reference, several genes in the pKpQIL-like clade carried large, private in-frame indels. These included insertions in *traD* (156 bp), *traN* (147 bp), *traV* (54 bp) and *traG* (33 bp), and a deletion in *traQ* (45 bp). Treating each distinct coding sequence as an allele, no allele carried by the clade at any of the 25 genes occurred outside it (Supplementary File 1). Together, these features distinguished the pKpQIL-like T4SS_F_ as a discrete *Klebsiella*-associated lineage.

### Plasmid gene content tracked F-like type IV secretion system relatedness after accounting for host phylogeny

If the clade boundary delimited a gene pool rather than the conjugation machinery alone, plasmid gene content should track T4SS_F_ relatedness independently of the host chromosomes carrying them. More closely related T4SS_F_ may occur on plasmids with more similar gene content. However, plasmid gene content may also covary with host relatedness because plasmid lineages can be associated with host lineages [10]. We therefore tested the relationship between T4SS_F_ phylogenetic distance and non-T4SS_F_ plasmid gene-content distance while accounting for host phylogenetic distance.

Excluding the four reference T4SS_F_ (F, pKpQIL, pSLT and R100), we identified 2,882 non-T4SS_F_ plasmid gene clusters across the 196 T4SS_F_ in the phylogenetic reconciliation sample (see Methods). We found that all three distances were associated. T4SS_F_ phylogenetic distance correlated with plasmid gene-content distance (*R*^2^ = 0.675), host phylogenetic distance with T4SS_F_ phylogenetic distance (*R*^2^ = 0.422), and host phylogenetic distance with plasmid gene-content distance (*R*^2^ = 0.407). Pairwise distance plots are shown in Supplementary Figure 2.

These associations persisted after accounting for the third distance measure. Adding host phylogenetic distance to the T4SS_F_–gene-content model increased explained variation only modestly (Δ*R*^2^ = 0.027, partial *R*^2^ = 0.082), although host distance remained associated with T4SS_F_ distance (*t*_19,110_ = 41.3, *p*-value *<* 0.001, 1,000 permutations). Conversely, adding T4SS_F_ distance to the host–gene-content model increased explained variation substantially (Δ*R*^2^ = 0.286, partial *R*^2^ = 0.483; *t*_19,110_ = 134, *p*-value *<* 0.001, 1,000 permutations). Overall, these results indicated that T4SS_F_ relatedness accounted for plasmid gene-content variation that host phylogenetic distance did not, with host distance making a smaller independent contribution.

### Extensive plasmid gene acquisition fell on the branches founding the pKpQIL-like clade

Our distance-based analyses showed that T4SS_F_ relatedness was strongly associated with plasmid gene-content similarity, but did not identify where this differentiation arose on the phylogeny. We first sought to establish the most probable ancestral host state and localise the transition from *Escherichia* into *Klebsiella*. We restricted the analysis to all 196 non-reference T4SS_F_ sampled from *Escherichia* (144/196) and *Klebsiella* (52/196) and reconstructed ancestral host states on the rooted phylogeny. We inferred *Escherichia* as the ancestral state and identified the branch marking the transition to *Klebsiella* (Figures 3a–b).

**Figure 3:**
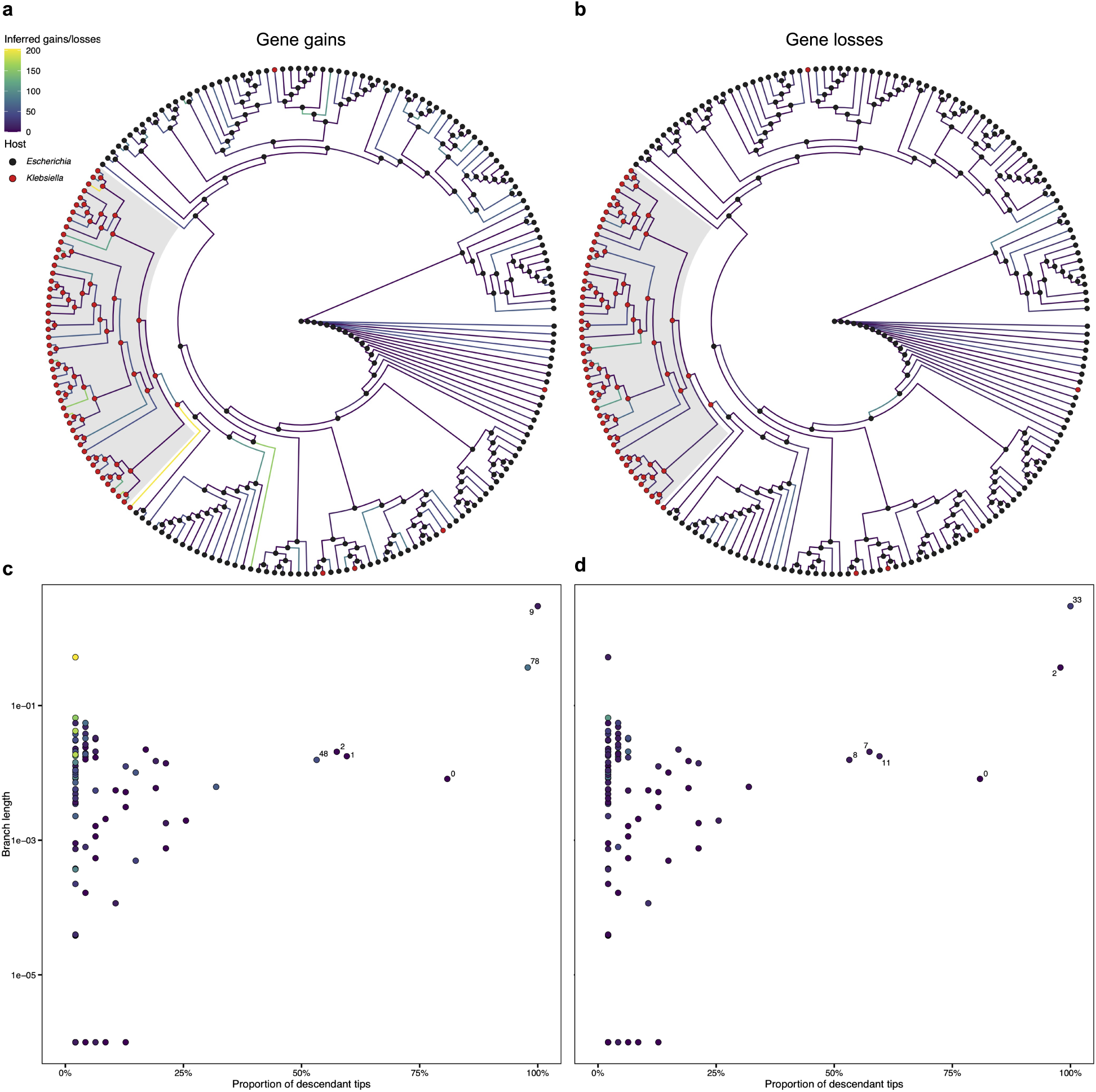
Ancestral state analyses of the F-like type IV secretion systems and carrier plasmids. The top row shows the phylogeny of the 196 non-reference F-like type IV secretion system (T4SS_F_) plasmids, drawn as a cladogram, with branches coloured by the number of inferred non-T4SS_F_ plasmid gene gains (**a**) and losses (**b**). Tips show the observed host genus and internal nodes the reconstructed host genus. The grey-shaded clade denotes the pKpQIL-like clade; the *Klebsiella*-associated intermediate I1 branches immediately basal to it. The bottom row shows the 93 branches descending from the inferred *Escherichia*-to-*Klebsiella* transition (the 47 tips comprising the clade and I1). The proportion of these tips subtended by each branch is plotted against its branch length (substitutions per site, log scale), with points coloured by inferred gene gains (**c**) and losses (**d**). Branches subtending more than half of these tips are labelled with their inferred gains or losses. Zero-length branches were set to 10*^−^*^5^ for the reconstruction and appear along the lower edge. All panels share one colour scale for gene gains/losses.

Next, we characterised the gene content of the 196 T4SS_F_-carrying plasmids, identifying 2,882 non-T4SS_F_ gene clusters, of which 47.2% (1,359/2,882) were exclusive to the pKpQIL-like clade and 41.2% (1,188/2,882) to the remainder. Only 9.6% (276/2,882) were shared across the clade boundary. The remaining 2.0% (59/2,882) were confined to the intermediate I1. No gene cluster was present in all 196 plasmids.

We reconstructed the ancestral presence or absence of each cluster and counted inferred gains and losses on each branch of the phylogeny. Within the 46 T4SS_F_ of the pKpQIL-like clade, gene-content change was concentrated on a small number of branches but also occurred repeatedly at shallower phylogenetic depths (Figures 3a–d). Two deep branches stood out. The transition branch itself, ancestral to all 47, carried 9 gains against 33 losses, whereas the branch founding the pKpQIL-like clade, ancestral to 46/47, carried 78 gains against 2 losses. These 78 genes included functions associated with plasmid stability (toxin–antitoxin systems including *higBA*, *hipB*, *tacT1* and a RelE/StbE-family toxin, plus *psiB* and *cls*), replication and partitioning (*repA*, *repB*, *copB* and *spo0J*), iron uptake (the complete *fecIRABCDE* ferric-citrate locus), and antirestriction and restriction–modification (*ardA*, *areA*, *hsdM* and an adenine-specific methyltransferase).

Of the other four branches subtending more than half of these tips, three carried at most 2 gains and 11 losses, whereas the fourth, ancestral to 25/47 (53.2%), carried 48 gains against 8 losses. Substantial turnover was also observed on the short terminal branches, where individual lineages sometimes showed extensive combinations of gains and losses (Figures 3a–d). Thus, gene-content evolution within the *Klebsiella*-associated lineage was episodic, with pronounced acquisition early in its diversification.

### The pKpQIL-like clade was depleted of antimicrobial resistance genes despite longer plasmids

The distinct evolutionary history of the pKpQIL-like plasmids raised a practical question for clinical genomic surveillance. Was this distinction reflected in the plasmid features routinely used to characterise clinical isolates? Surveillance commonly records antimicrobial resistance (AMR) genes and replicon types, but these features may not capture the evolutionary relationships of conjugation machinery. We therefore examined whether AMR carriage and replicon profiles differed between the pKpQIL-like clade and other T4SS_F_ lineages.

We restricted the analysis to 195 of the 196 non-reference T4SS_F_, excluding the intermediate I1, whose position on the backbone leaves it in neither group. We then compared the 46 T4SS_F_ of the pKpQIL-like clade with the other 149 (Supplementary Table 3).

Plasmids that acquire AMR genes also gain length, so a comparison of raw proportions alone cannot separate differential gene acquisition from differences in plasmid size [42]. We therefore modelled AMR gene counts per plasmid as a function of group with log(plasmid length) as a covariate (see Methods). The fitted scaling was super-linear (AMR genes, exponent 3.54, *p*-value *<* 0.001), consistent with resistance islands contributing much of the additional sequence.

Carriage was lower in the pKpQIL-like clade, where 21.7% (10/46) of plasmids carried any AMR gene and 15.2% (7/46) a *β*-lactamase, against 57.0% (85/149) and 43.6% (65/149) among the other T4SS_F_. Length-adjusted AMR gene counts were 8.9-fold higher among the other T4SS_F_ (95% CI 4.9–16.6, *p*-value *<* 0.001), with the same direction for *β*-lactamases alone (3.9-fold, 95% CI 2.0–8.4, *p*-value *<* 0.001). The clade nonetheless contained the longest plasmids (median 153.7 kbp against 119.2 kbp), meaning the length adjustment strengthened rather than explained the contrast.

Moreover, replicon typing showed the same split (Supplementary Table 4). The pKpQIL-like clade shared no replicon combination with the other T4SS_F_, with most of its plasmids carrying a single pair, IncFII(pKP91) and IncFII(pAR0022) (31/46). Overall, therefore, both AMR carriage and replicon identity distinguished the pKpQIL-like clade from the other plasmids.

### TraN receptor specificity tracked F-like type IV secretion system divergence, not host receptor availability

If divergence of the conjugation machinery delimited the pKpQIL-like clade, the component determining which recipients the associated plasmid could enter should have diverged with it. TraN mediates mating-pair stabilisation by binding an outer-membrane protein on the recipient, and its variants bind distinct receptors (TraN*α* binds OmpW, TraN*β* binds OmpK36, and TraN*γ* binds OmpA) [7]. We therefore typed the *traN* allele of all 196 non-reference T4SS_F_ against the three variants represented among our reference plasmids, and annotated all host chromosomes for the cognate receptors (Figure 4; see Methods).

**Figure 4:**
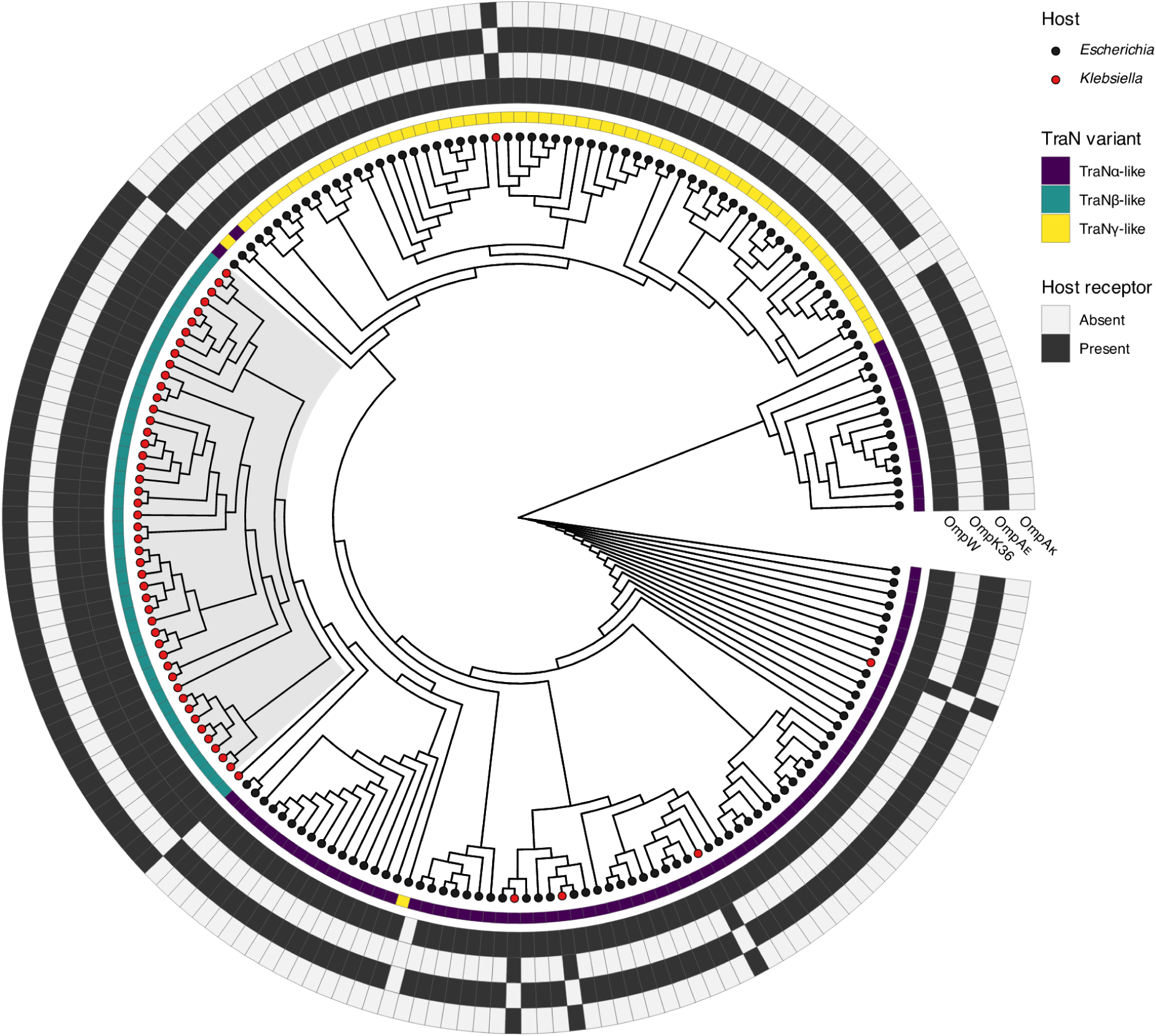
TraN variants and host receptor repertoires across the F-like type IV secretion system phylogeny. The 196 F-like type IV secretion systems (T4SS_F_) sampled from *Escherichia* and *Klebsiella*, shown as a cladogram of the same rooted phylogeny as Figure 3, with tips coloured by host genus. The grey shading marks the pKpQIL-like clade; the *Klebsiella*-associated intermediate I1 branches immediately basal to it. The inner ring gives the TraN variant of each T4SS_F_, assigned to the nearest reference variant by patristic distance on the *traN* consensus gene tree (TraN*α*, which binds OmpW; TraN*β*, OmpK36; TraN*γ*, OmpA). The outer rings give the presence or absence of each candidate receptor in the host chromosome (see Methods). Because receptor specificity is allele-level, OmpA is reported separately for the *Escherichia* (OmpA_E_) and *Klebsiella* (OmpA_K_) alleles, whereas OmpW, which supports transfer in both genera, is merged across them.

All 46 non-reference T4SS_F_ of the pKpQIL-like clade carried a TraN*β*-like allele, and the only TraN*β*-like allele elsewhere on the phylogeny belonged to the closest *Klebsiella*-associated intermediate I1. No *Escherichia*-associated T4SS_F_ carried one. Moreover, this concordance did not reflect low sequence diversity within the clade. Its 46 T4SS_F_ carried 35 distinct *traN* alleles, against 79 among the 149 T4SS_F_ elsewhere, so 0.76 alleles per system within the clade against 0.53 elsewhere. The clade’s *traN* therefore diversified at least as freely as elsewhere without ever leaving the TraN*β* variant.

Receptor availability did not explain this partition. We scored each of the 196 non-reference T4SS_F_ sampled from *Escherichia* and *Klebsiella* for the receptors encoded by its own host chromosome; these came from 194 isolates, 2 of which carried two T4SS_F_. OmpW was present for 195/196 (99.5%), and OmpK36 for all 52 *Klebsiella*-associated T4SS_F_. The genus-matched OmpA was present for all 52 *Klebsiella*-associated and 141/144 (97.9%) *Escherichia*-associated T4SS_F_. Since the receptors themselves were near-universal, receptor specificity tracked T4SS_F_ diversification rather than the distribution of receptors among hosts.

### TraN variants delimited public sequence database plasmid diversity

Having characterised F-like plasmids in a UK clinical BSI collection, we next asked how TraN variants related to whole-plasmid diversity in publicly available sequences. Whilst it is known that TraN variants associate with distinct host distributions, their correspondence with broader plasmid relatedness remains unexplored [7].

We first curated a sample of 5,566 NCBI-derived circular plasmid sequences, each carrying a single copy of TraN*α* (1,702/5,566), TraN*β* (2,203/5,566), or TraN*γ* (1,661/5,566). We then compared the TraN variants to plasmid host taxonomy (Supplementary Table 5). The TraN*α* plasmids were hosted by a mixture of *Escherichia* (1,005/1,702), *Klebsiella* (332/1,702), and *Salmonella* (259/1,702). In contrast, the TraN*β* plasmids were dominated by *Klebsiella* (2,102/2,203), and the TraN*γ* plasmids by *Escherichia* (1,510/1,661). All three variants nonetheless occurred in both *Escherichia* and *Klebsiella*, so they did not simply relabel host genus.

Lastly, we clustered the plasmids using pling, an algorithm that calculates plasmid–plasmid similarity scores based on gene-agnostic structural rearrangements, which represent putative evolutionary events. Clusters therefore group plasmids that share an overall architecture. This placed 5,551/5,566 plasmids into 1,781 clusters with median size 1 (range 1–308), of which 73.0% (1,301/1,781) were singletons. We then asked how far cluster membership determined TraN variant. Of the 480 clusters containing more than one plasmid, 99.4% (477/480) carried a single variant, and 99.9% (4,246/4,250) of the plasmids in them carried their cluster’s majority variant. Permuting variant labels across plasmids while holding the clustering fixed gave only 17.6% single-variant clusters, so this nesting far exceeded chance (*p*-value *<* 0.001, 1,000 permutations). Equivalently, a plasmid’s variant was almost fully resolved by its cluster, so that knowing which cluster a plasmid belonged to was almost sufficient to know its TraN variant (homogeneity 0.997, against 0.331 under 1,000 permutations, *p*-value *<* 0.001), though each variant spanned many clusters (completeness 0.179). Therefore, structural relatedness among sequenced F-like plasmids almost never crossed a TraN variant boundary, indicating that TraN variation delimited plasmid diversity across public sequence databases.

## Discussion

Plasmids do not fit a conventional understanding of species. Nevertheless, we can take cues from the study of bacterial chromosomes, where restricted gene exchange between diverging lineages is a signature of species boundaries [1]. Conjugation machinery drives the spread of plasmids, and hence might restrict the gene pool they can readily access, for example, by shaping their host range. We explored this possibility by reconstructing the evolutionary history of the F-like type IV secretion system, and found that, whilst 6 lineages spread from *Escherichia* to *Klebsiella* on occasion, only one diverged and expanded.

The diverged pKpQIL-like clade exhibited analogous properties to a bacterial species. Inferred conjugative gene transfers were enriched within the clade and depleted across its boundary. Its conjugative genes had also diverged in sequence, carrying clade-specific alleles with large in-frame insertions and deletions. The wider plasmid gene pool divided in the same way, since T4SS_F_ relatedness remained strongly associated with plasmid gene-content similarity after accounting for host relatedness, and 47.2% of non-T4SS_F_ gene clusters were exclusive to the clade, against 9.6% shared across its boundary. F-like replicons are known to partition into host-associated groups with distinct gene pools [43], and accessory gene repertoire similarity correlates with core gene divergence in F-like plasmids [44, 45]; our results indicate that these divisions follow the conjugation machinery. We therefore suggest that plasmids can diversify through peripatric speciation, in which a small founding population becomes isolated from its ancestral gene pool and subsequently diverges and expands. For a plasmid, a single successful transfer constitutes such a founding population, and the isolation that follows need not be spatial but can arise from reduced co-residence with its relatives.

The rarity of this event is perhaps notable. *Escherichia* and *Klebsiella* co-inhabit the human gut and urinary tract, providing opportunities for their plasmid populations to encounter one another, and co-residence of T4SS_F_ was evident in our collection, where 80 isolates carried multiple T4SS_F_ that could in principle recombine. Moreover, the host receptors used by the TraN variants were near-universal among the chromosomes we examined, indicating that any T4SS_F_ could, in theory, evolve to target a given host receptor. So, why did we only observe one expansion into *Klebsiella*? We propose that transfer into a new host lineage is easy, but establishment is hard. Existing work has suggested that F-like plasmids can have narrower realised host ranges than under permissive experimental conditions [10, 7], and their transfer is biased towards kin [11]. The ancestral state reconstruction identified 78 gene gains against 2 losses on the branch founding the pKpQIL-like clade, spanning replication, partitioning, stability, antirestriction and iron-uptake functions and coinciding with a shift to *Klebsiella*-type replicons, which suggests that establishing in a new host lineage required substantial adaptation, possibly through recombination with resident *Klebsiella* plasmids.

Once established in *Klebsiella*, two mechanisms could maintain this isolation. Firstly, TraN mediates recipient recognition by binding outer-membrane receptors [7, 46]. All members of the pKpQIL-like clade carried the *Klebsiella*-specific TraN*β*, which was otherwise absent from the phylogeny except in the closely related intermediate I1. The remaining plasmids carried either TraN*α*, which supports conjugation into both genera, or TraN*γ*, which favours transfer into *Escherichia*. The evolution of TraN*β* may therefore have restricted the ability of pKpQIL-like plasmids to enter *Escherichia*, limiting their access to the wider plasmid gene pool. The second mechanism concerns the compatibility of acquired conjugative genes within the diverged T4SS_F_. The diverged alleles within the clade contained several large, in-frame indels, suggestive of the indel-driven diversification of bacteriophage tail fibres involved in host recognition [47]. Such divergence may also reduce the compatibility of incoming alleles with the wider T4SS_F_ machinery, making the resulting mutant less effective at conjugation. Functional studies should therefore investigate combinations of naturally occurring variants rather than individual alleles in isolation.

The association between conjugation machinery and gene-pool boundaries was not confined to our sample. Across 5,566 plasmids from public sequence databases, clustered by gene-agnostic structural rearrangement, a cluster almost never spanned more than one TraN variant, and since all three variants occurred in both focal genera, this partition was not a restatement of the host associations of plasmid lineages. This suggests that the conjugation machinery marks the boundaries of plasmid gene pools more generally, and that a single locus can be sufficient to identify them.

The boundary we described also had a clinical signature. The pKpQIL-like clade comprised the longest plasmids yet carried fewer AMR determinants than the other T4SS_F_, consistent with resistance islands being shared among closely related plasmids but seldom among distant ones [48], and indicating that establishment in a new host genus and continued participation in resistance-gene exchange are separable outcomes.

This study has several limitations. First, we excluded T4SS_F_ missing any of the 25 genes used in our phylogenetic reconciliation analysis. Given the diversity of conjugative genes and the difficulty of annotating them reliably, this reduced the risk of false negatives but prevented us from modelling loss under reconciliation. This exclusion was not host-neutral, since 48.8% (395/810) of *Escherichia*-associated T4SS_F_ were retained against 30.8% (56/182) of *Klebsiella*-associated T4SS_F_. Second, multi-species phylogenies are difficult to infer, and our GTDB-based placement mapped multiple chromosomes to the same tip. Within-species distances were consequently low, and host distance approximated a binary distinction between *E. coli* and *K. pneumoniae*, so the estimated partial *R*^2^ for host relatedness may underestimate its contribution. Relatedly, the pKpQIL-like clade is entirely *Klebsiella*-associated and only 5 *Klebsiella*-associated T4SS_F_ fell outside it, so clade membership and host genus are nearly collinear within our collection. We therefore compared the clade with the other T4SS_F_ rather than attempting to separate the two, and our AMR results should be read as a contrast between a derived lineage and the rest of the phylogeny rather than between host genera. A further caveat applies to the public sequence analysis. *traN* lies inside the backbone from which the structural clustering is computed, so the nesting partly reflects co-inheritance of a linked locus rather than an independent effect of receptor specificity. We therefore read TraN variation as a marker of plasmid structural lineage rather than as the demonstrated cause of the boundary. Excising *traN* before clustering would not resolve this, since the locus spans a median of 1,848 bp against a median plasmid length of 130 kbp and its removal would leave the clustering essentially unchanged.

A further set of limitations concerns measurement. First, we defined non-T4SS_F_ plasmid genes as those outside the 25-gene set used for phylogenetic analysis, and additional variable or hard-to-annotate transfer genes can occur within T4SS_F_ [41]. For example, *traJ* has a divergent C-terminal region [26]. Such genes could have entered our plasmid gene-content analysis and contributed to inferred gains and losses, although their impact is likely limited relative to the 2,882 gene clusters considered. Second, a small number of gene families showed greater uncertainty between independent phylogenetic runs, potentially reflecting within-gene recombination (Supplementary Table 2); we retained posterior distributions of gene trees rather than relying on single topologies, allowing AleRax to propagate gene-tree uncertainty through reconciliation. Finally, our TraN variant assignments were based on phylogenetic relationships rather than direct functional assays. We inferred receptor specificity from published experiments on reference alleles, and our reference set lacked a TraN*δ* representative, so assignments of TraN*α* and TraN*γ* rested on smaller distances than the TraN*β* assignment on which our main conclusions depend. Direct transfer experiments will be needed to establish the receptor specificities of the naturally occurring alleles and determine how they affect host range.

Plasmids are routinely classified by replicon or relaxase family, or by whole-sequence similarity, and we asked at the outset whether such groups correspond to lineages maintained by barriers to gene exchange. In our case, replicon repertoire marked a clear boundary. What such markers cannot provide is an explanation for why the group exists. Because recipient specificity determines which cells a plasmid can enter, and so which other plasmids it meets, the conjugation machinery both marks the boundaries of plasmid gene pools and offers a mechanism for them.

## Data availability

Isolate reads and assemblies are archived on NCBI under the BioProject accessions PRJEB93885 and PRJEB108305 [20]. Isolate assembly details and accession tables are archived on FigShare at https://doi.org/10.6084/m9.figshare.32326584. We additionally detail the isolate metadata generated for this study in Supplementary File 2.

## Code availability

Code and instructions to reproduce the analyses in this study are provided in https://github.com/wtmatlock/plasmid-t4ss.

## Author contributions

WM conceptualised the study, conducted the analysis, and wrote the original draft. All other authors are listed alphabetically by surname. GF, RCM, AJM, and TAW provided methodological guidance. SL, DN, and NS facilitated access to and use of the NEKSUS dataset. All authors reviewed the manuscript.

## Acknowledgements

The authors thank Jukka Corander, Edward Feil, Zamin Iqbal, and Sonja Lehtinen for the helpful discussions. The authors also thank the NEKSUS consortium: Lucinda Barrett, Conor Bowman, Jenny Bradbury, Nicholas Brown, Ian Butler, Nicola Childs, Arthur Clegg, Caroline Cullerton, Simon Eccles, Mark Garvey, Katie Hopkins, Katie Jeffrey, Christopher R. Jones, Jonathan Lambourne, Alan McNally, Robert Morran, Jasvir Nahl, Sarah Oakley, Poorvi Patel, Valentina Pennetta, James Price, Paul Randell, Gillian Rodger, Julie Samuel, Kavita Sethi, Gabriella Shanks, Samuel Stafford, Jumoke Sule, Samuel Tetley, Uchenna Ume, and Martin Williams.

---

**Supplementary Figure 1:**
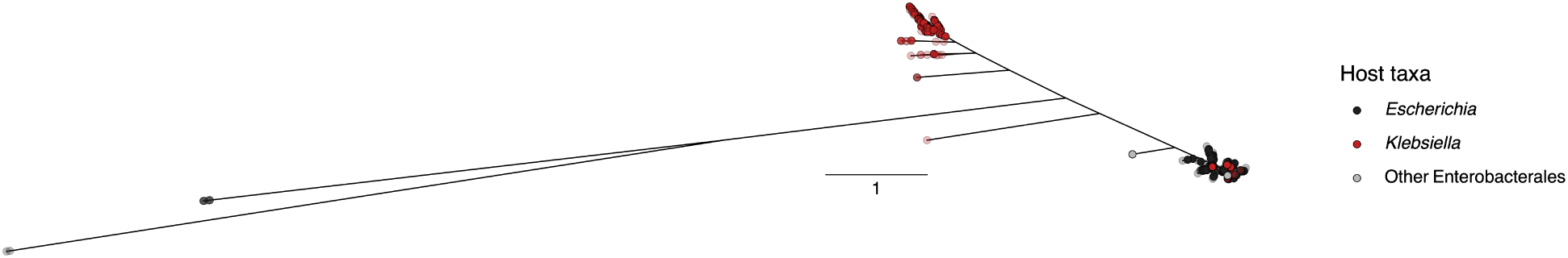
Gene-content-unfiltered phylogeny of all candidate F-like type IV secretion systems. Partitioned maximum-likelihood phylogeny of the 993 candidate T4SS_F_ and 4 references, in which each of the 26 reference-shared loci formed its own partition and a locus absent from a T4SS_F_ entered as missing data rather than excluding it (see Methods). Tips are coloured by host genus, and reduced in transparency if they did not feature in the phylogenetic reconciliation sample of 200 T4SS_F_. The scale bar is in the number of substitutions per site.

**Supplementary Figure 2:**
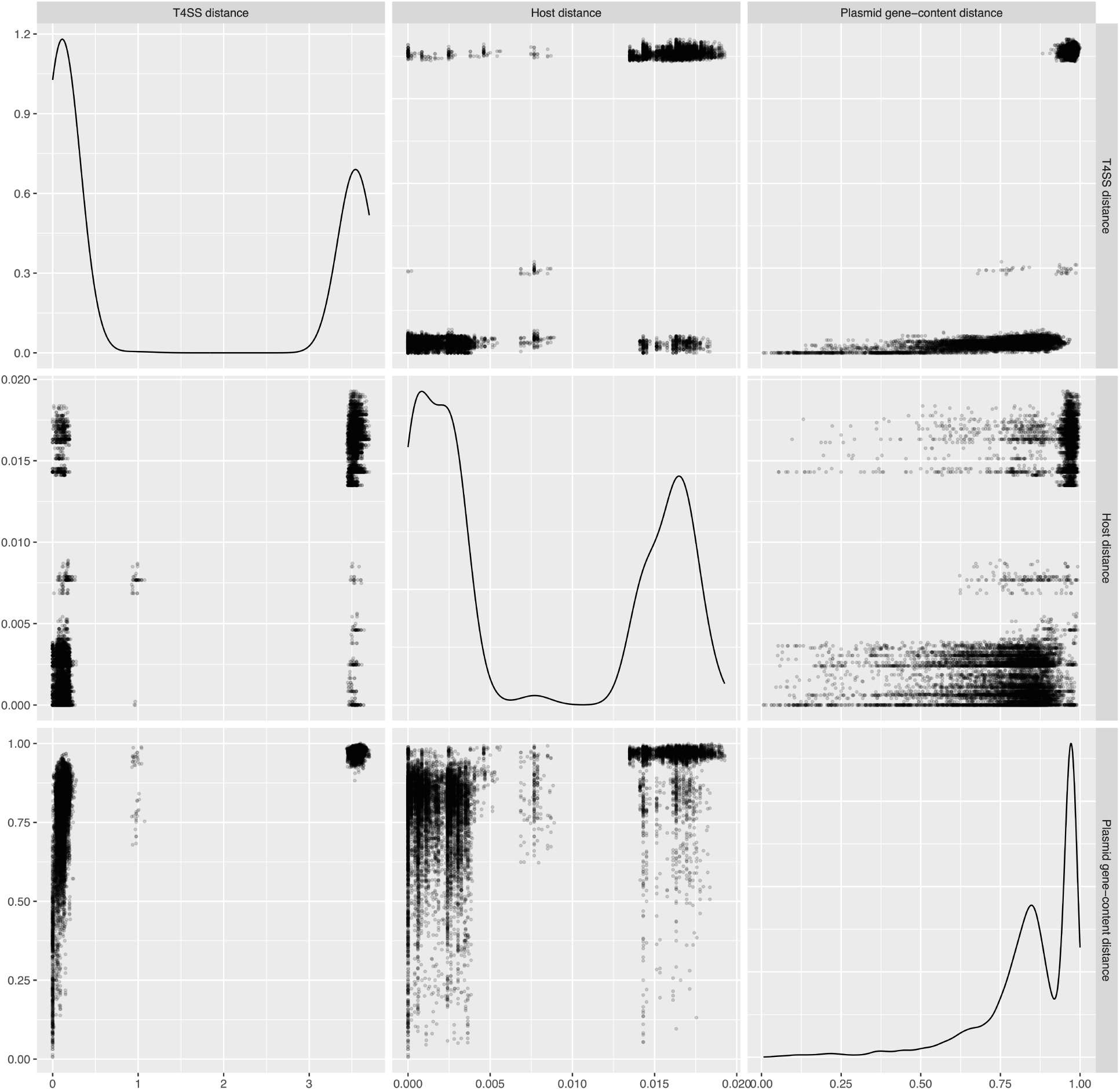
Pairwise distances between F-like type IV secretion systems. All 19,110 pairwise comparisons among the 196 non-reference F-like type IV secretion systems (T4SS_F_) in the phylogenetic reconciliation sample, for T4SS_F_ phylogenetic distance, host chromosome phylogenetic distance, and non-T4SS_F_ plasmid gene-content (Jaccard) distance. Off-diagonal panels plot each pair of measures against one another, and diagonal panels show the marginal density of each measure. Because every T4SS_F_ contributes to many comparisons, these points are not independent, and the associations were tested accordingly (see Methods).

**Supplementary Table 1:** Effect of excluding each core conjugative gene on F-like type IV secretion system retention and host representation. The four reference F-like type IV secretion system (T4SS_F_) share 26 genes, giving 26 possible 25-gene subsets, each defined by the single gene excluded. Absence columns count the T4SS_F_ in which that gene was not annotated, among the 810 *Escherichia*-associated and 182 *Klebsiella*-associated T4SS_F_ of the 993 candidates; the remaining one was associated with *Citrobacter freundii* and is included in the retained totals but not in the per-genus absence columns. Retention counts give the T4SS_F_ carrying a complete complement of the remaining 25 genes. The criterion required at least 50 retained T4SS_F_ from each focal host genus. Rows are ordered by *Klebsiella* retention, then by total retention, then alphabetically.

| Gene excluded | Absent in *Escherichia* | Absent in *Klebsiella* | T4SS<sub>F</sub> retained | *Escherichia* retained | *Klebsiella* retained | Criterion met |
|---|---|---|---|---|---|---|
| None |  |  | 359 | 342 | 17 | No |
| *traJ* | 107 | 131 | 451 | 395 | 56 | Yes |
| *traY* | 24 | 109 | 378 | 349 | 29 | No |
| *traS* | 384 | 19 | 696 | 668 | 27 | No |
| *traT* | 5 | 26 | 361 | 342 | 19 | No |
| *trbB* | 11 | 6 | 361 | 344 | 17 | No |
| *trbE* | 22 | 10 | 360 | 343 | 17 | No |
| *traA* | 6 | 0 | 359 | 342 | 17 | No |
| *traB* | 4 | 0 | 359 | 342 | 17 | No |
| *traC* | 2 | 0 | 359 | 342 | 17 | No |
| *traD* | 0 | 0 | 359 | 342 | 17 | No |
| *traE* | 2 | 0 | 359 | 342 | 17 | No |
| *traF* | 8 | 6 | 359 | 342 | 17 | No |
| *traG* | 5 | 6 | 359 | 342 | 17 | No |
| *traH* | 7 | 6 | 359 | 342 | 17 | No |
| *traI* | 0 | 0 | 359 | 342 | 17 | No |
| *traK* | 3 | 0 | 359 | 342 | 17 | No |
| *traL* | 2 | 0 | 359 | 342 | 17 | No |
| *traM* | 0 | 0 | 359 | 342 | 17 | No |
| *traN* | 6 | 5 | 359 | 342 | 17 | No |
| *traQ* | 19 | 6 | 359 | 342 | 17 | No |
| *traU* | 3 | 0 | 359 | 342 | 17 | No |
| *traV* | 2 | 0 | 359 | 342 | 17 | No |
| *traW* | 3 | 0 | 359 | 342 | 17 | No |
| *traX* | 0 | 0 | 359 | 342 | 17 | No |
| *trbC* | 4 | 5 | 359 | 342 | 17 | No |
| *trbI* | 3 | 0 | 359 | 342 | 17 | No |

**Supplementary Table 2:** Convergence diagnostics for the 25 F-like type IV secretion system gene families. ASDSF, average standard deviation of split frequencies; PSRF, potential scale reduction factor. Maximum split SD is the largest between-run standard deviation among bipartitions occurring at a frequency of at least 0.10 in one or more runs. The final column gives the number of these bipartitions with an inter-run standard deviation greater than 0.10, as a ratio of the total number of bipartitions considered.

| Gene | ASDSF | Max split SD | Mean PSRF | Max PSRF | *n*<sub>SD>0.10</sub> |
|---|---|---|---|---|---|
| *traA* | 0.010 | 0.039 | 1.000 | 1.018 | 0/144 |
| *traB* | 0.037 | 0.344 | 1.005 | 1.545 | 25/178 |
| *traC* | 0.011 | 0.111 | 1.000 | 1.013 | 5/155 |
| *traD* | 0.010 | 0.067 | 1.001 | 1.034 | 0/179 |
| *traE* | 0.010 | 0.035 | 1.000 | 1.029 | 0/89 |
| *traF* | 0.010 | 0.056 | 1.001 | 1.134 | 0/155 |
| *traG* | 0.010 | 0.081 | 1.000 | 1.018 | 0/218 |
| *traH* | 0.010 | 0.040 | 1.000 | 1.019 | 0/176 |
| *traI* | 0.020 | 0.252 | 1.001 | 1.090 | 12/191 |
| *traK* | 0.010 | 0.065 | 1.000 | 1.023 | 0/168 |
| *traL* | 0.010 | 0.037 | 0.999 | 1.019 | 0/39 |
| *traM* | 0.009 | 0.031 | 1.000 | 1.010 | 0/79 |
| *traN* | 0.010 | 0.060 | 1.000 | 1.011 | 0/203 |
| *traQ* | 0.010 | 0.037 | 1.000 | 1.019 | 0/123 |
| *traS* | 0.010 | 0.041 | 1.000 | 1.014 | 0/109 |
| *traT* | 0.010 | 0.039 | 1.000 | 1.015 | 0/123 |
| *traU* | 0.010 | 0.051 | 1.000 | 1.017 | 0/167 |
| *traV* | 0.023 | 0.372 | 1.011 | 2.697 | 8/151 |
| *traW* | 0.010 | 0.066 | 1.000 | 1.023 | 0/114 |
| *traX* | 0.010 | 0.089 | 1.001 | 1.090 | 0/151 |
| *traY* | 0.010 | 0.033 | 1.000 | 1.006 | 0/91 |
| *trbB* | 0.010 | 0.076 | 1.000 | 1.016 | 0/178 |
| *trbC* | 0.010 | 0.072 | 1.000 | 1.018 | 0/177 |
| *trbE* | 0.010 | 0.049 | 1.000 | 1.010 | 0/117 |
| *trbI* | 0.010 | 0.042 | 1.000 | 1.012 | 0/141 |

**Supplementary Table 3:** Antimicrobial resistance gene carriage by F-like type IV secretion system phylogenetic context. Counts are for the 195 non-reference F-like type IV secretion systems (T4SS_F_) sampled from *Escherichia* and *Klebsiella*, excluding the intermediate T4SS_F_ I1 on the backbone ancestral to the pKpQIL-like clade. The clade is entirely *Klebsiella*-associated; the remaining 149 comprise 144 *Escherichia*-associated and 5 *Klebsiella*-associated T4SS_F_. Host genus is not shown as a separate stratum because clade membership and host genus cannot be separated in this collection. AMR genes were counted per plasmid as distinct AMRFinderPlus element symbols, and *β*-lactamases identified by the reported element class. Plasmid length was taken from the circular contig carrying each T4SS_F_.

| Phylogenetic context | *n* | Length, kbp<br>median (range) | Determinant | Carrying<br>*n* (%) | Per plasmid<br>median (range) |
|---|---|---|---|---|---|
| pKpQIL-like clade | 46 | 153.7 (73–259) | AMR genes | 10 (21.7) | 0 (0–12) |
|  |  |  | β-lactamases | 7 (15.2) | 0 (0–3) |
| Other T4SS<sub>F</sub> | 149 | 119.2 (58–201) | AMR genes | 85 (57.0) | 1 (0–14) |
|  |  |  | β-lactamases | 65 (43.6) | 0 (0–2) |

**Supplementary Table 4:** Replicon carriage by F-like type IV secretion system phylogenetic context. Counts are plasmids carrying each replicon, among the 187 of 195 non-reference F-like type IV secretion system (T4SS_F_) sampled from *Escherichia* and *Klebsiella* with at least one PlasmidFinder call, excluding the intermediate T4SS_F_ on the backbone ancestral to the pKpQIL-like clade; the 8 untyped plasmids were all *Escherichia*-associated. Plasmids commonly carry multiple replicons, so columns sum to more than the number of plasmids. Replicons are named as reported by PlasmidFinder.

| Replicon | pKpQIL-like clade<br>*n* = 46 | Other T4SS<sub>F</sub><br>*n* = 141 |
|---|---|---|
| IncFII_1_pKP91 | 34 | 0 |
| IncFII(pAR0022) | 32 | 0 |
| IncFIB(K)_1_Kpn3 | 23 | 0 |
| IncFIA(HI1)_1_HI1 | 16 | 1 |
| IncR | 4 | 0 |
| FII(pBK30683) | 3 | 0 |
| repB(R1701) | 2 | 0 |
| IncFIB(K)(pCAV1099-114) | 1 | 0 |
| IncX1 | 1 | 0 |
| IncX3 | 1 | 0 |
| IncFIB(AP001918) | 0 | 95 |
| IncFIC(FII) | 0 | 65 |
| Col156 | 0 | 48 |
| IncFIA | 0 | 39 |
| IncFII | 0 | 22 |
| IncFII(pRSB107)_1_pRSB107 | 0 | 19 |
| IncFII(pCoo)_1_pCoo | 0 | 8 |
| IncFII(29)_1_pUTI89 | 0 | 6 |
| IncFIB(pB171)_1_pB171 | 0 | 4 |
| IncFII(pHN7A8)_1_pHN7A8 | 0 | 3 |
| ColRNAI | 0 | 1 |
| IncFII(pAMA1167-NDM-5)_1_pAMA1167-NDM-5 | 0 | 1 |

**Supplementary Table 5:**
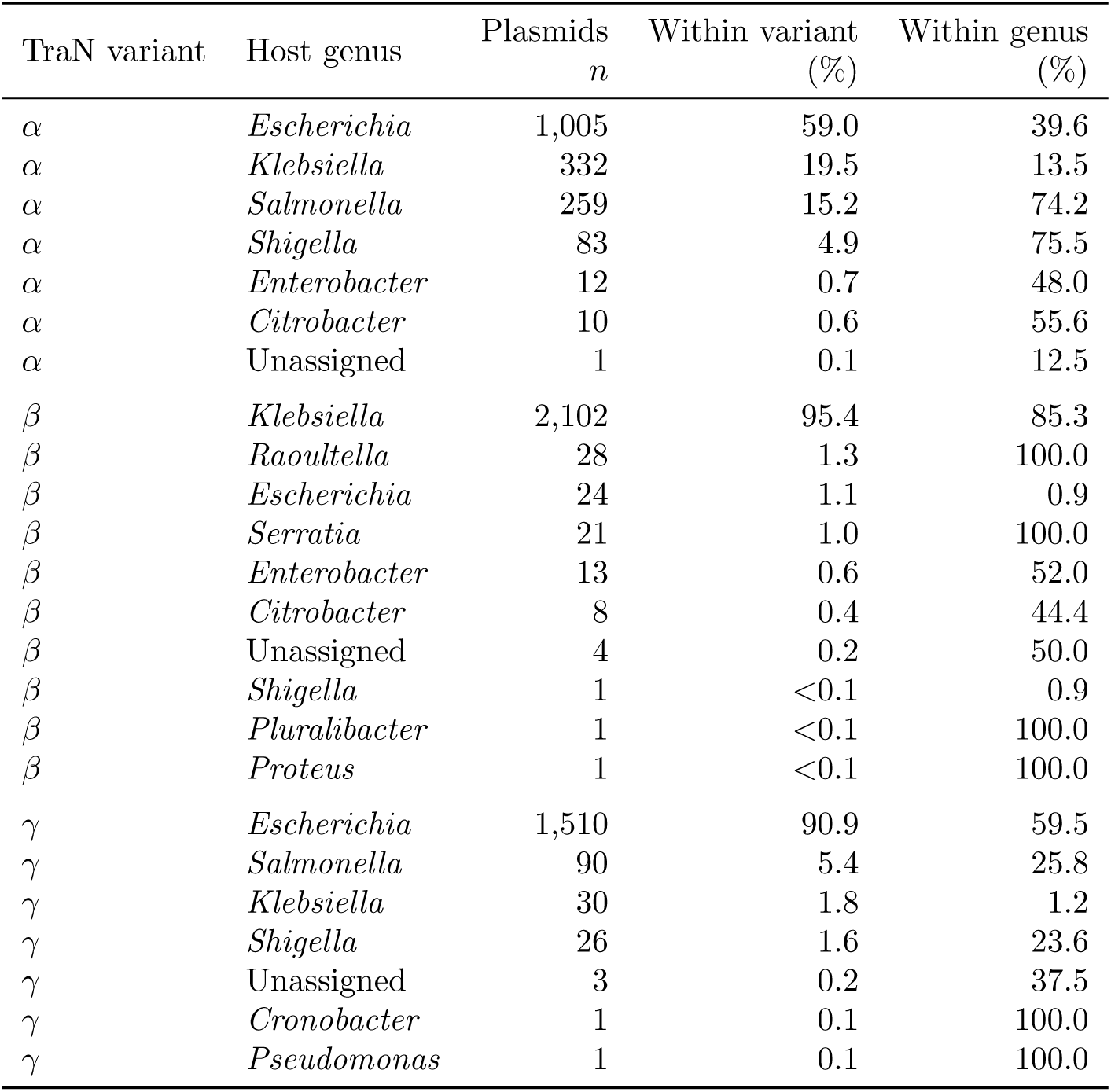
Host-genus distributions of TraN variants among plasmids from the public sequence dataset. Counts are for the 5,566 circular plasmids from PLSDB with a single assigned TraN variant. Percentages within TraN variant show the distribution of each variant across host genera; percentages within host genus show the distribution of variants among plasmids from that genus, and rest on small denominators for the rarer genera. “Unassigned” denotes records with no genus-level classification. Only observed combinations are shown.

