## Supplementary File 1 for "Conjugation machinery divergence defines F-like plasmid species"

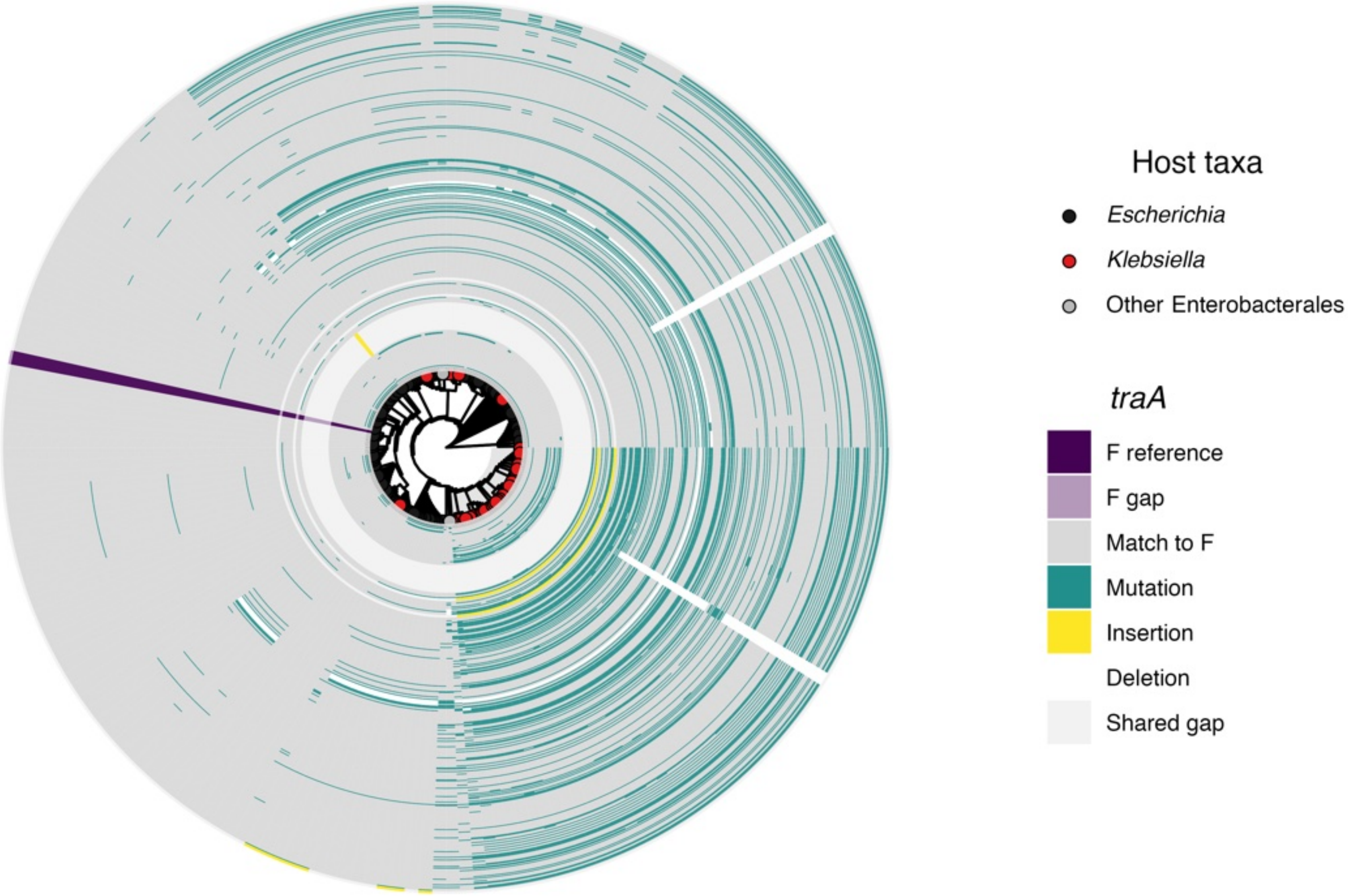


Host taxa
*Escherichia*
*Klebsiella*
Other Enterobacterales
*traA*
F reference
F gap
Match to F
Mutation
Insertion
Deletion
Shared gap

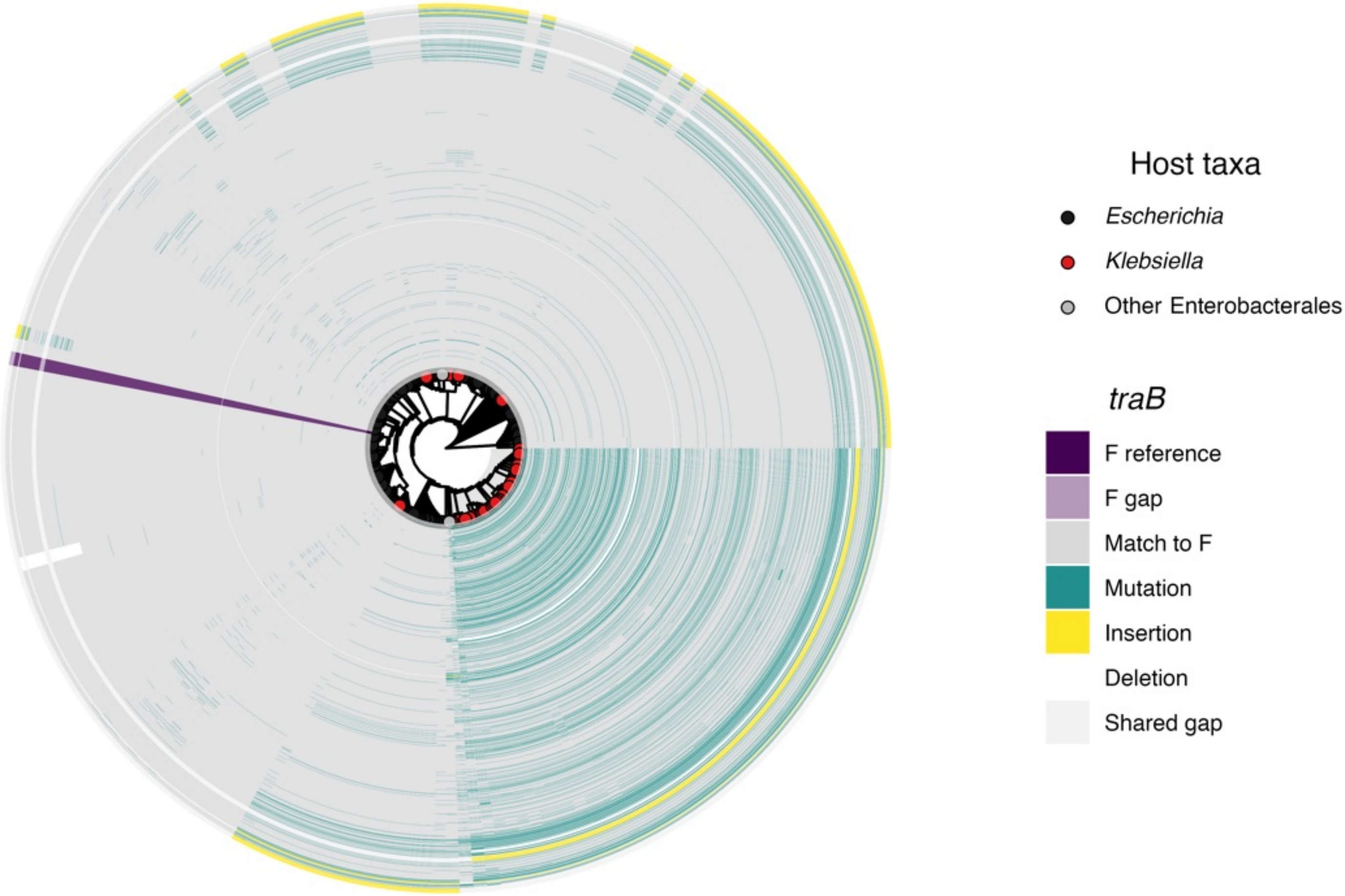

Host taxa
*Escherichia*
*Klebsiella*
Other Enterobacterales
*traB*
F reference
F gap
Match to F
Mutation
Insertion
Deletion
Shared gap

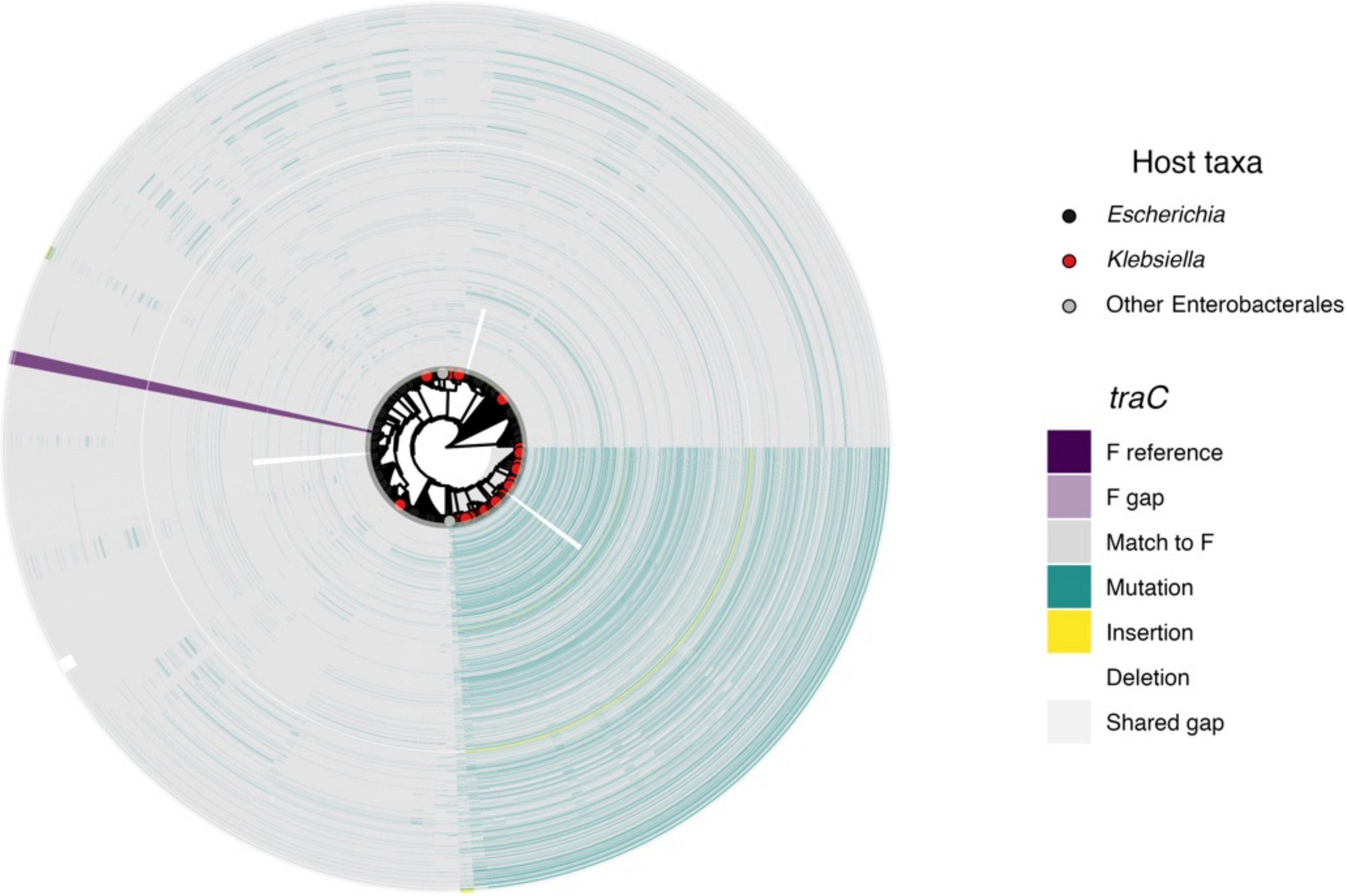

Host taxa
*Escherichia*
*Klebsiella*
Other Enterobacterales
*traC*
F reference
F gap
Match to F
Mutation
Insertion
Deletion
Shared gap

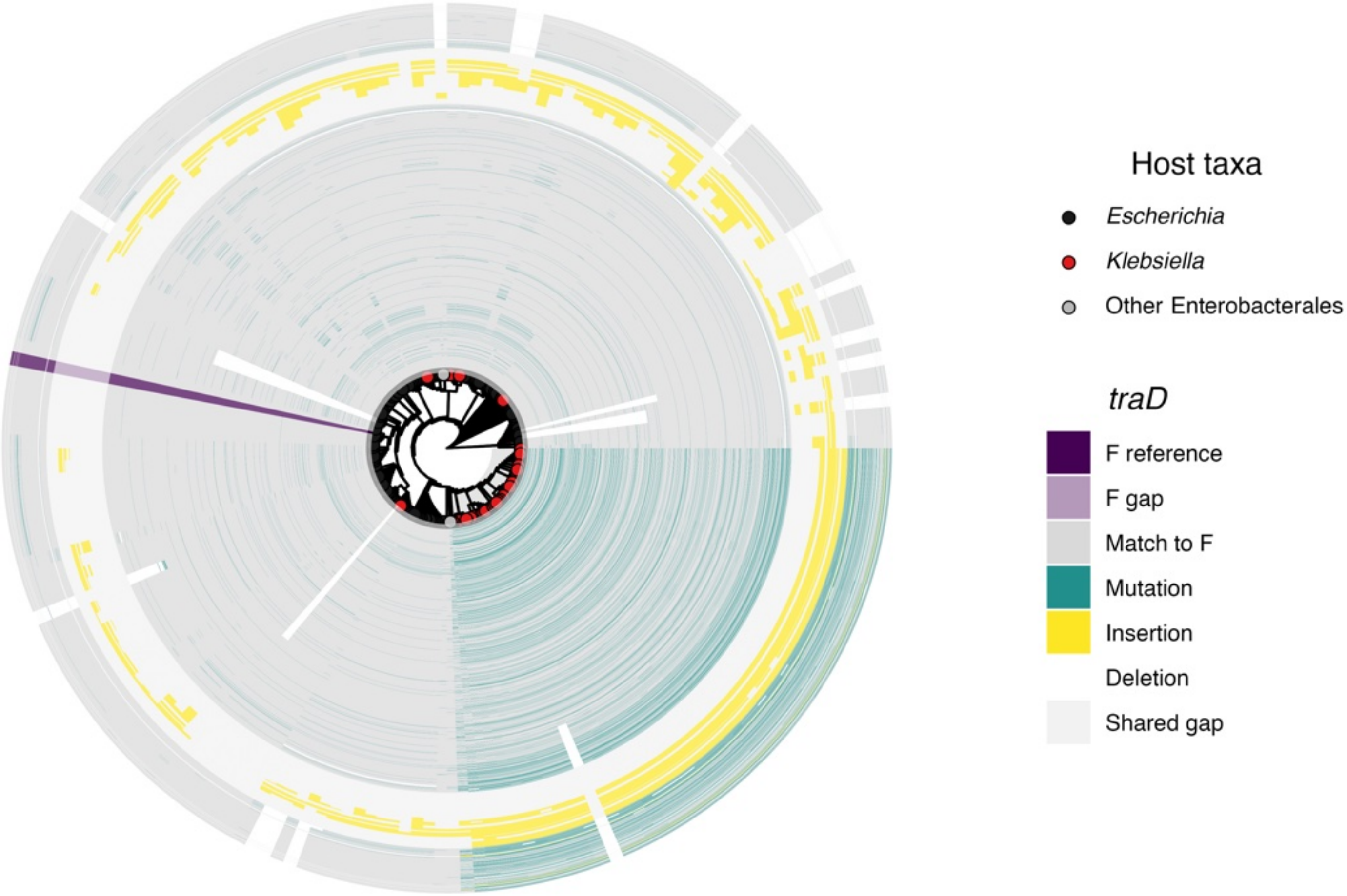

Host taxa
*Escherichia*
*Klebsiella*
Other Enterobacterales
*traD*
F reference
F gap
Match to F
Mutation
Insertion
Deletion
Shared gap

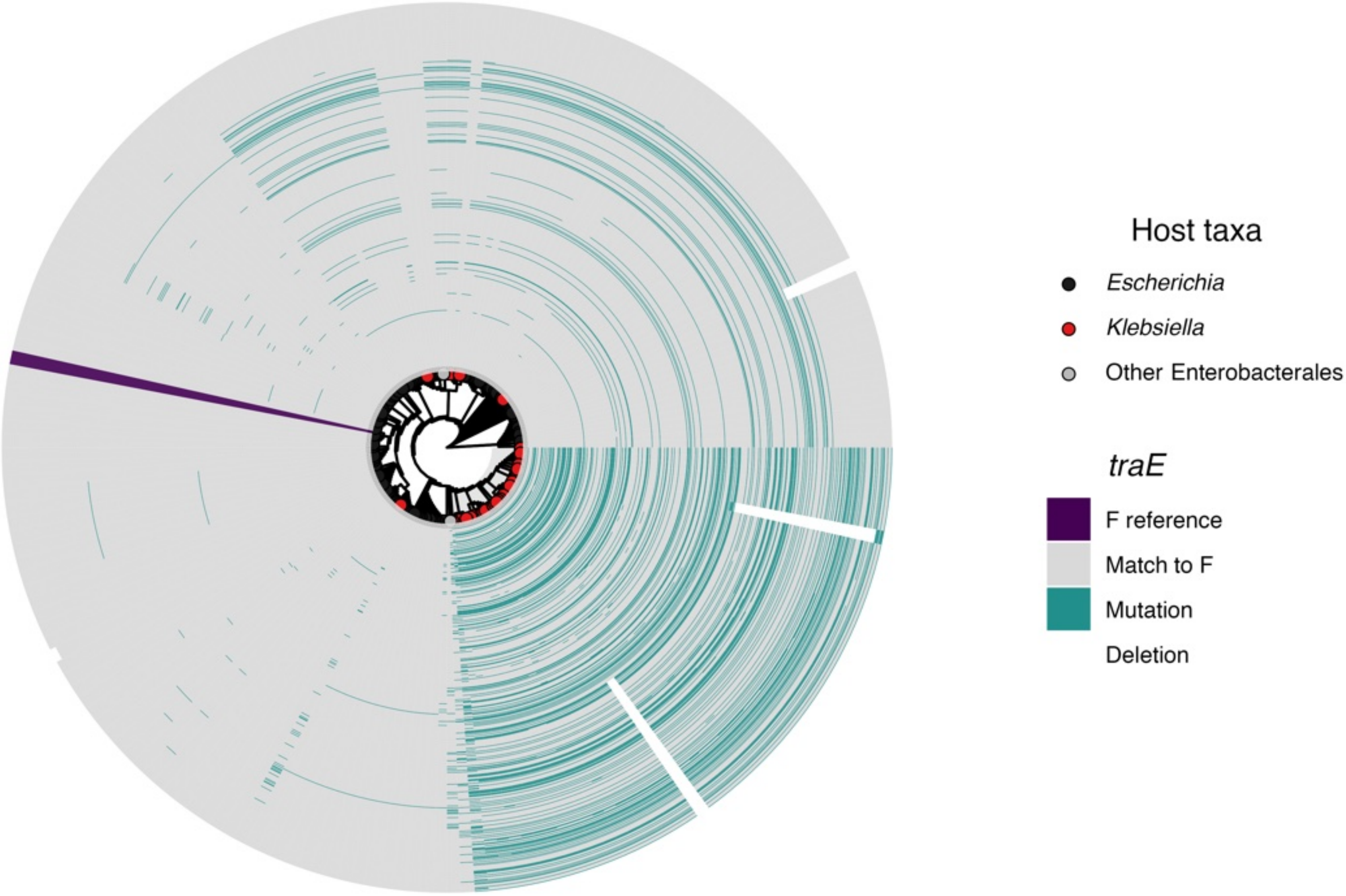


Host taxa
*Escherichia*
*Klebsiella*
Other Enterobacterales
*traE*
F reference
Match to F
Mutation
Deletion

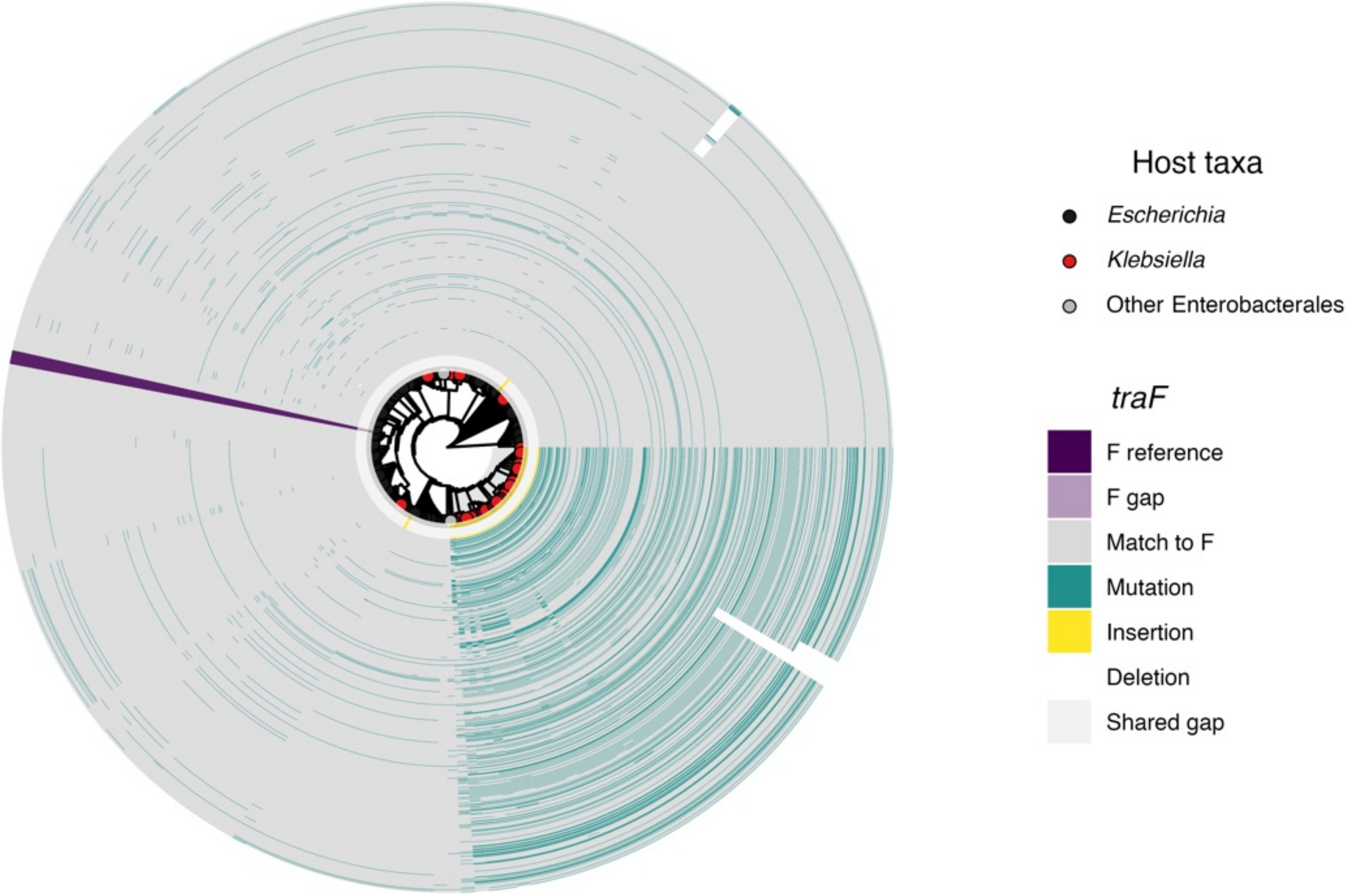


Host taxa
*Escherichia*
*Klebsiella*
Other Enterobacterales
*traF*
F reference
F gap
Match to F
Mutation
Insertion
Deletion
Shared gap

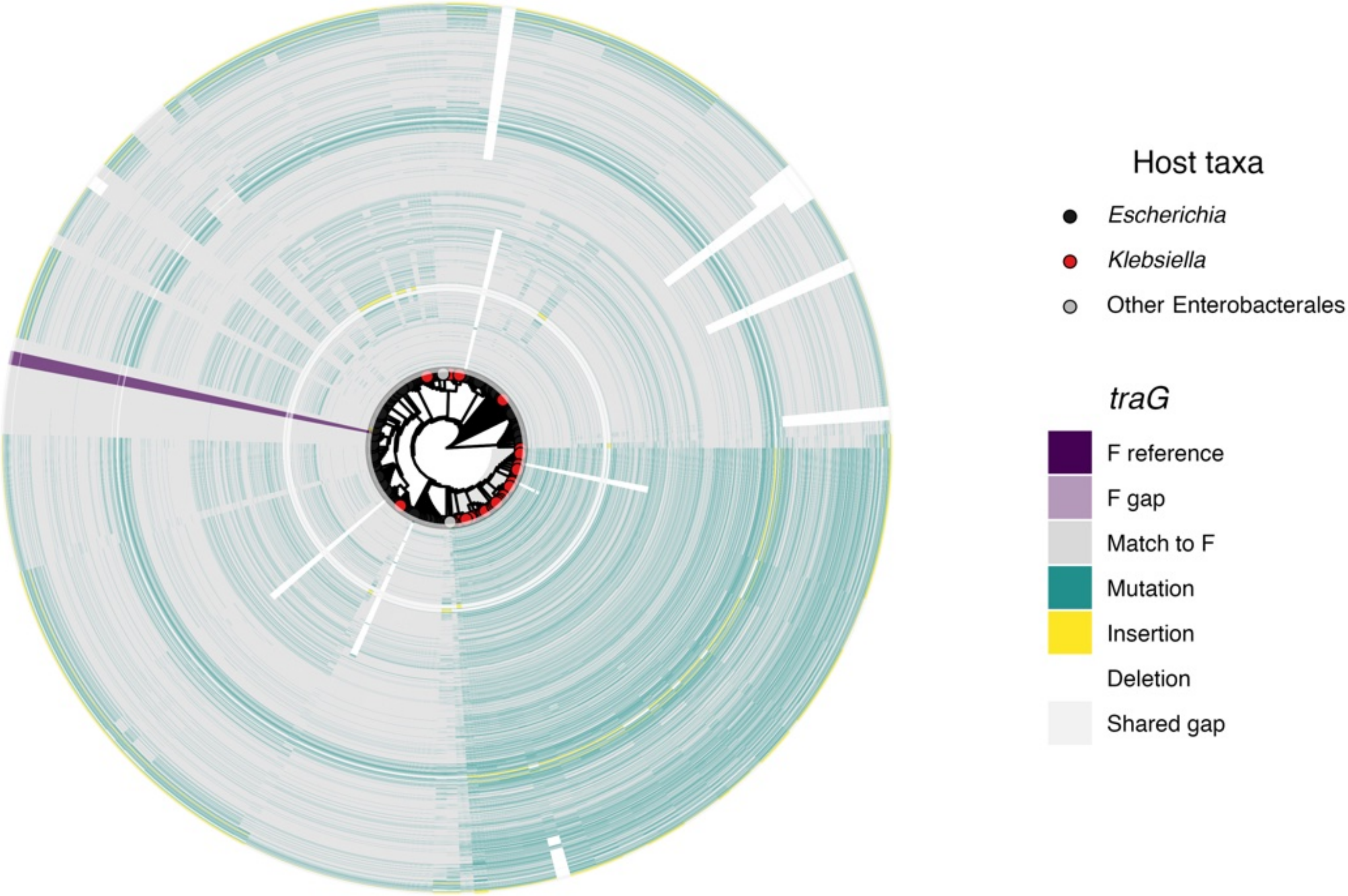

Host taxa
*Escherichia*
*Klebsiella*
Other Enterobacterales
*traG*
F reference
F gap
Match to F
Mutation
Insertion
Deletion
Shared gap

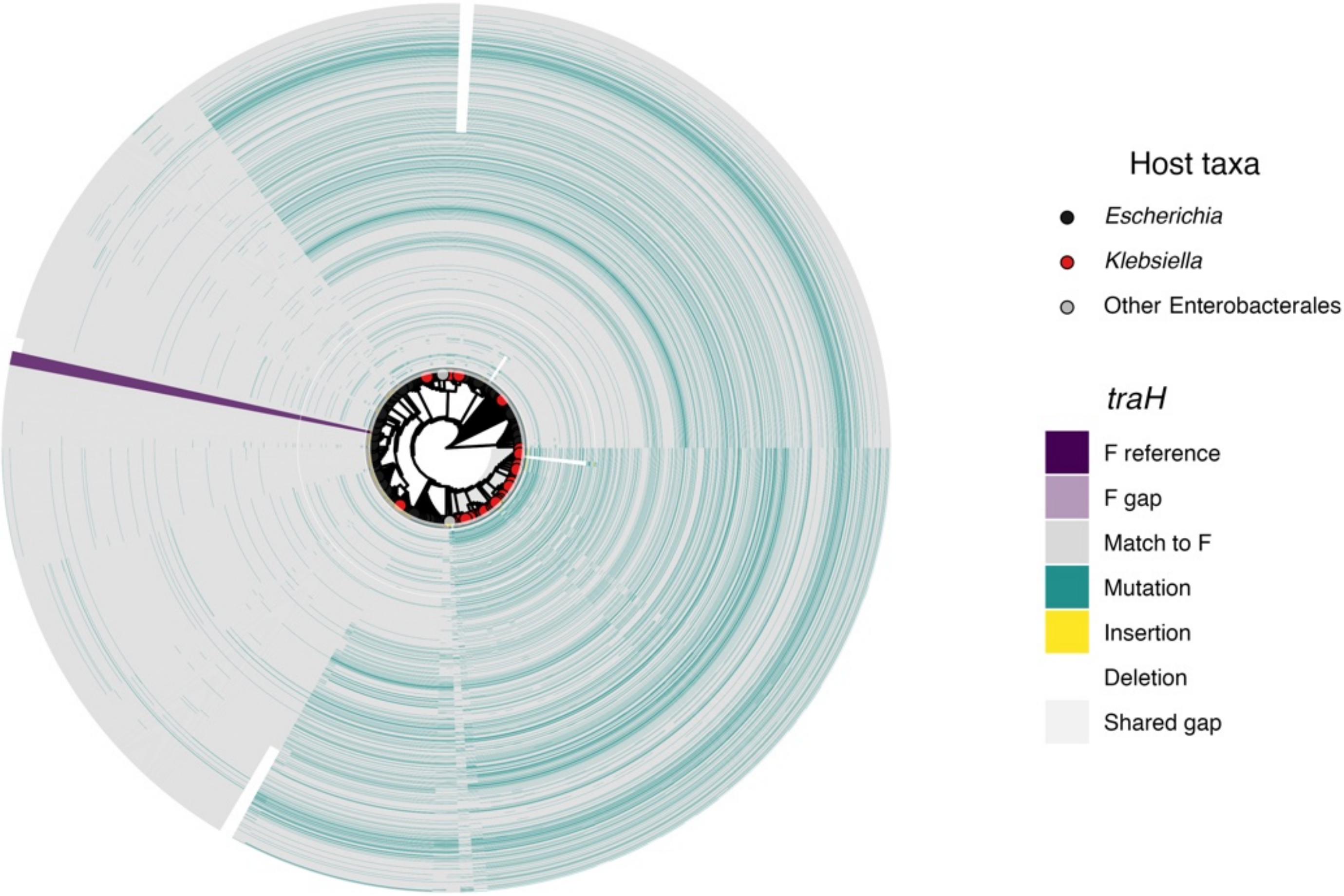

Host taxa
*Escherichia*
*Klebsiella*
Other Enterobacterales
*traH*
F reference
F gap
Match to F
Mutation
Insertion
Deletion
Shared gap

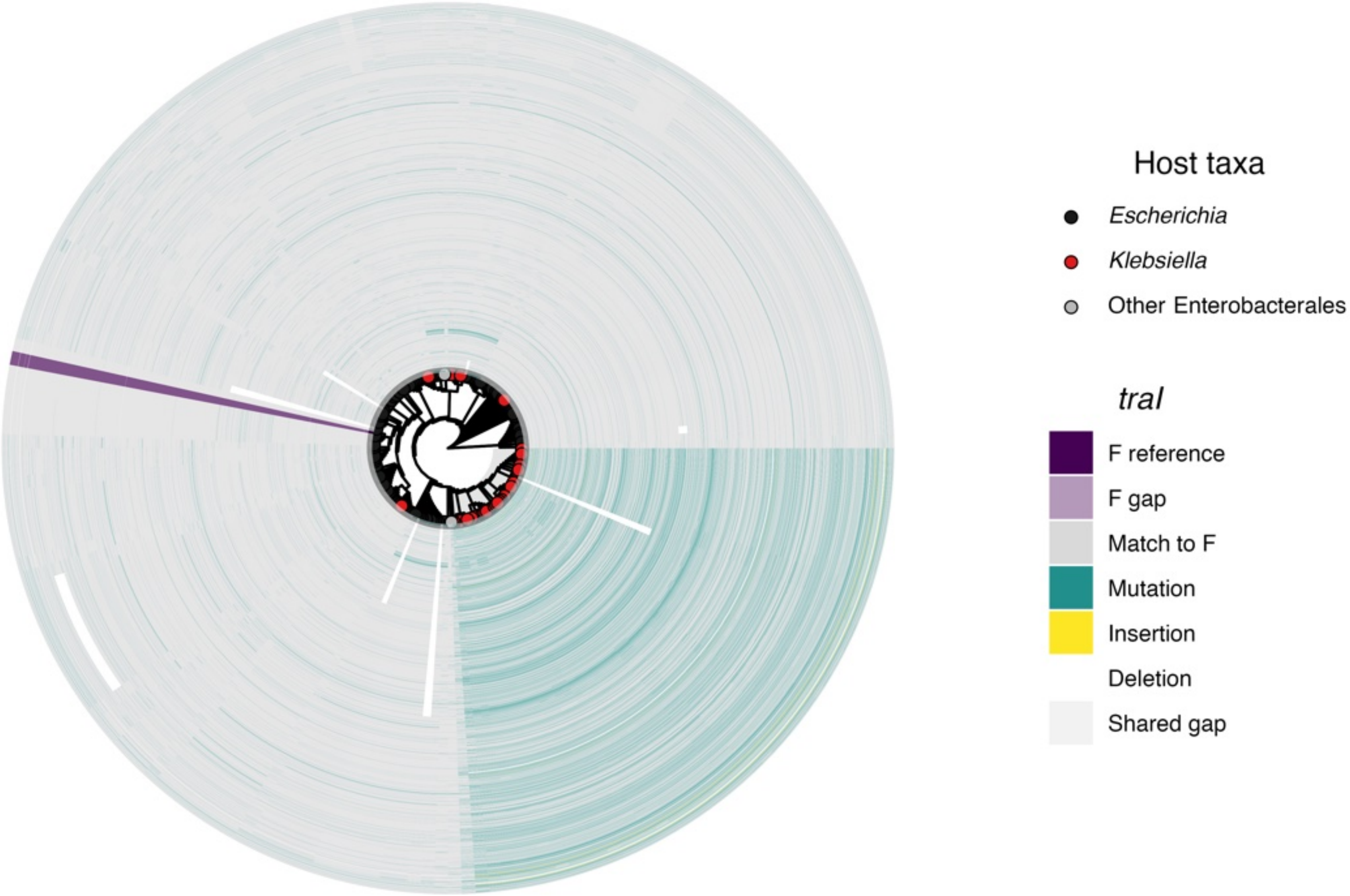

Host taxa
*Escherichia*
*Klebsiella*
Other Enterobacterales
*traI*
F reference
F gap
Match to F
Mutation
Insertion
Deletion
Shared gap

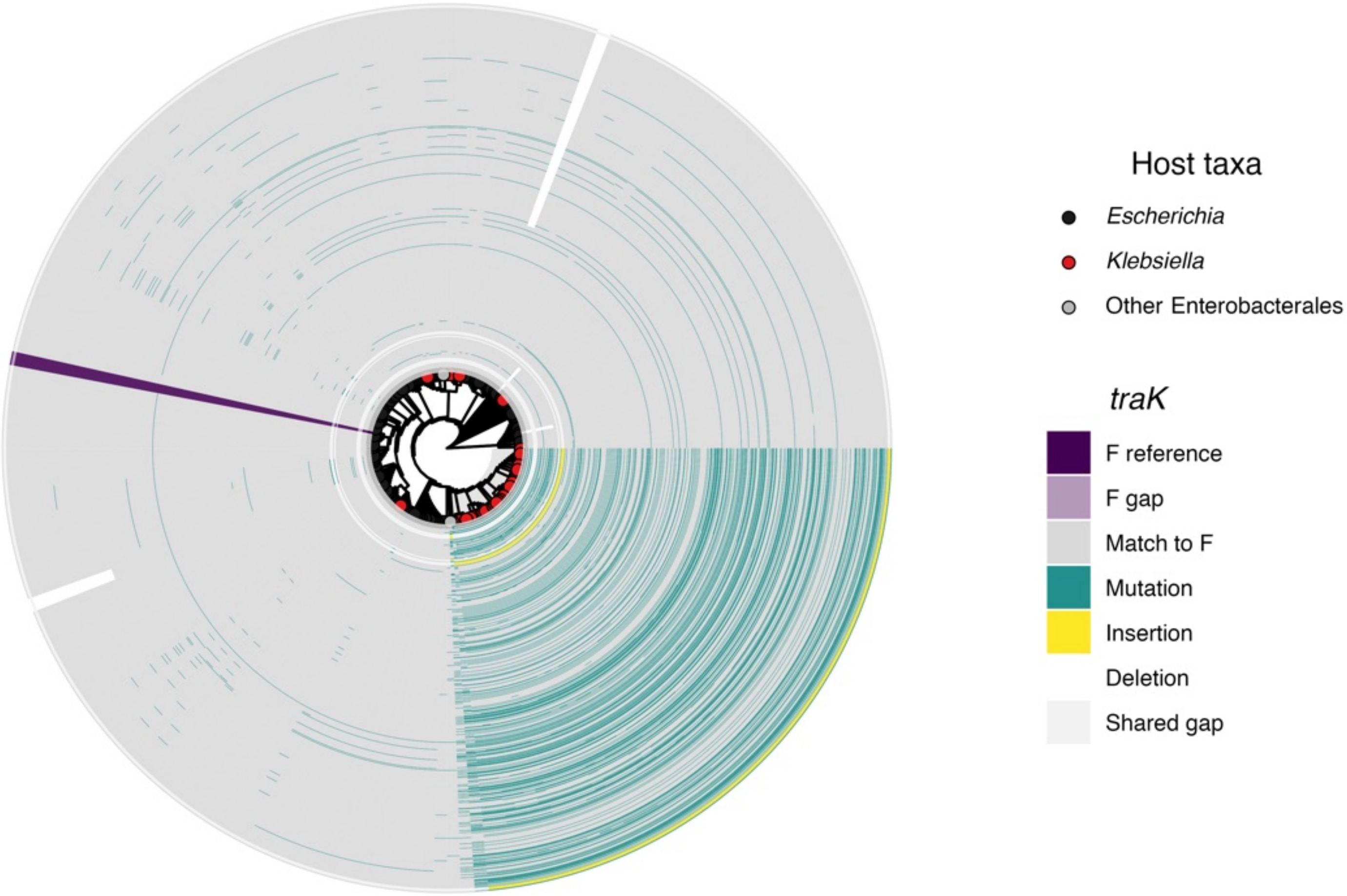

Host taxa
*Escherichia*
*Klebsiella*
Other Enterobacterales
*traK*
F reference
F gap
Match to F
Mutation
Insertion
Deletion
Shared gap

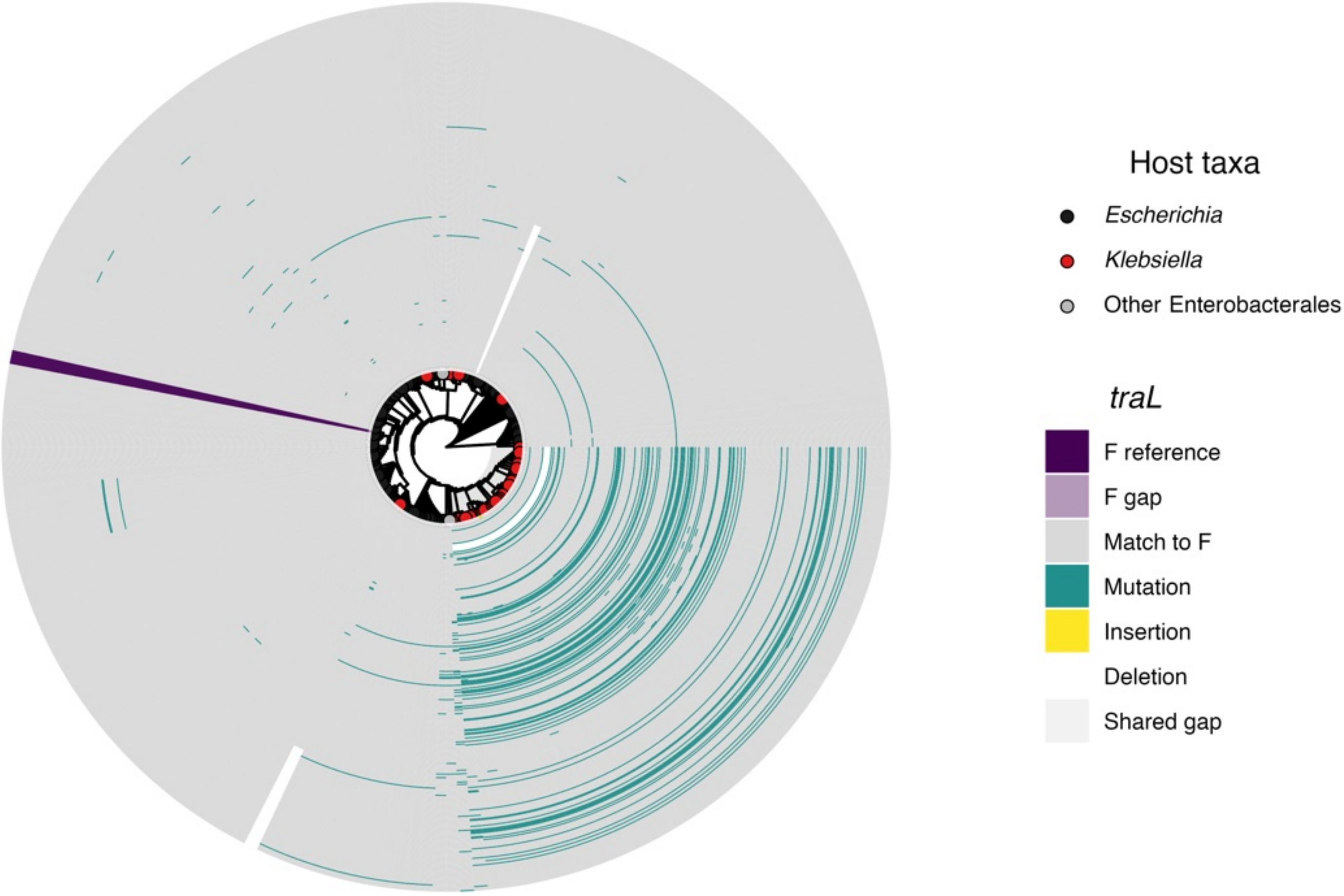

Host taxa
*Escherichia*
*Klebsiella*
Other Enterobacterales
*traL*
F reference
F gap
Match to F
Mutation
Insertion
Deletion
Shared gap

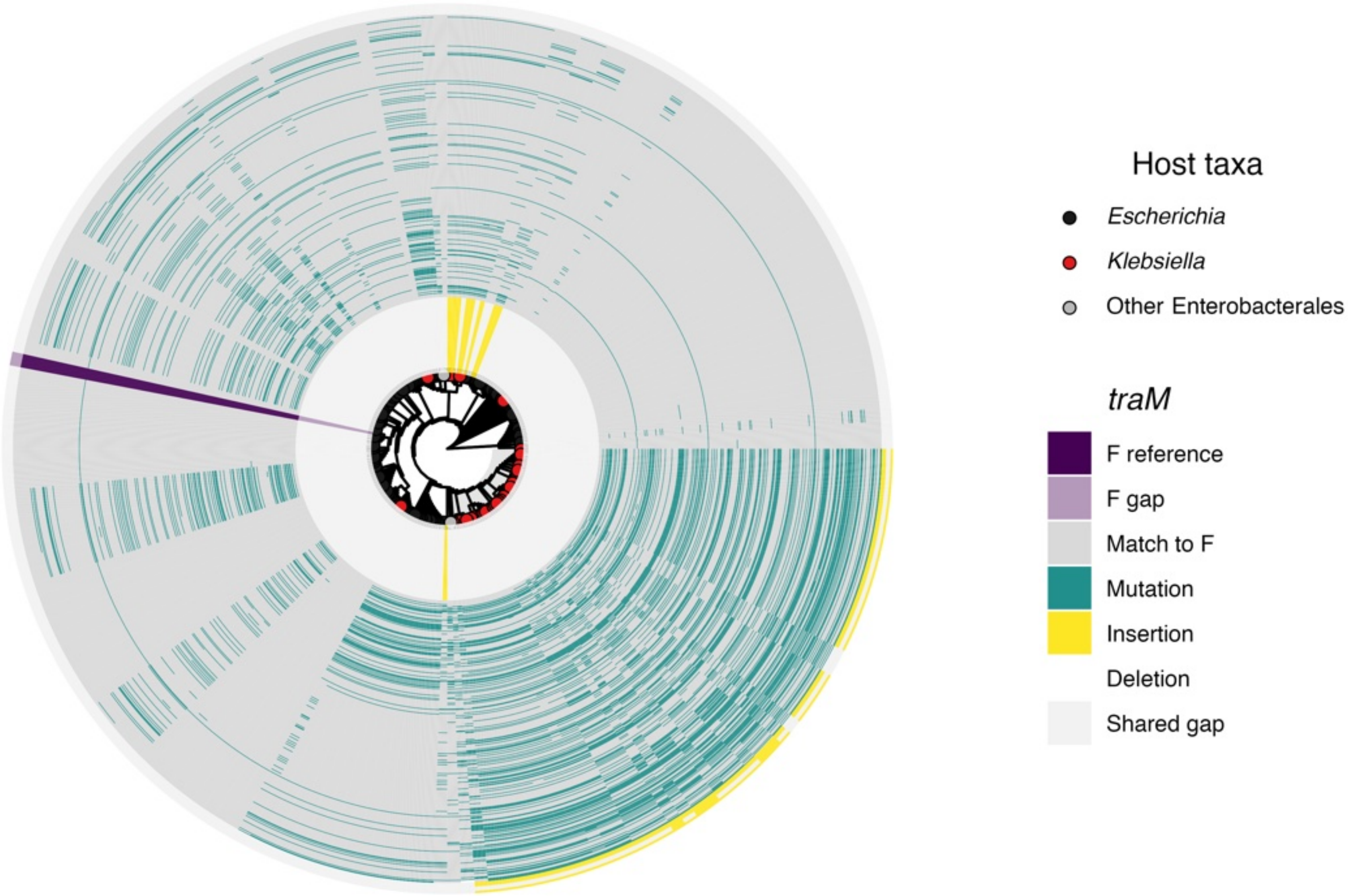

Host taxa
*Escherichia*
*Klebsiella*
Other Enterobacterales
*traM*
F reference
F gap
Match to F
Mutation
Insertion
Deletion
Shared gap

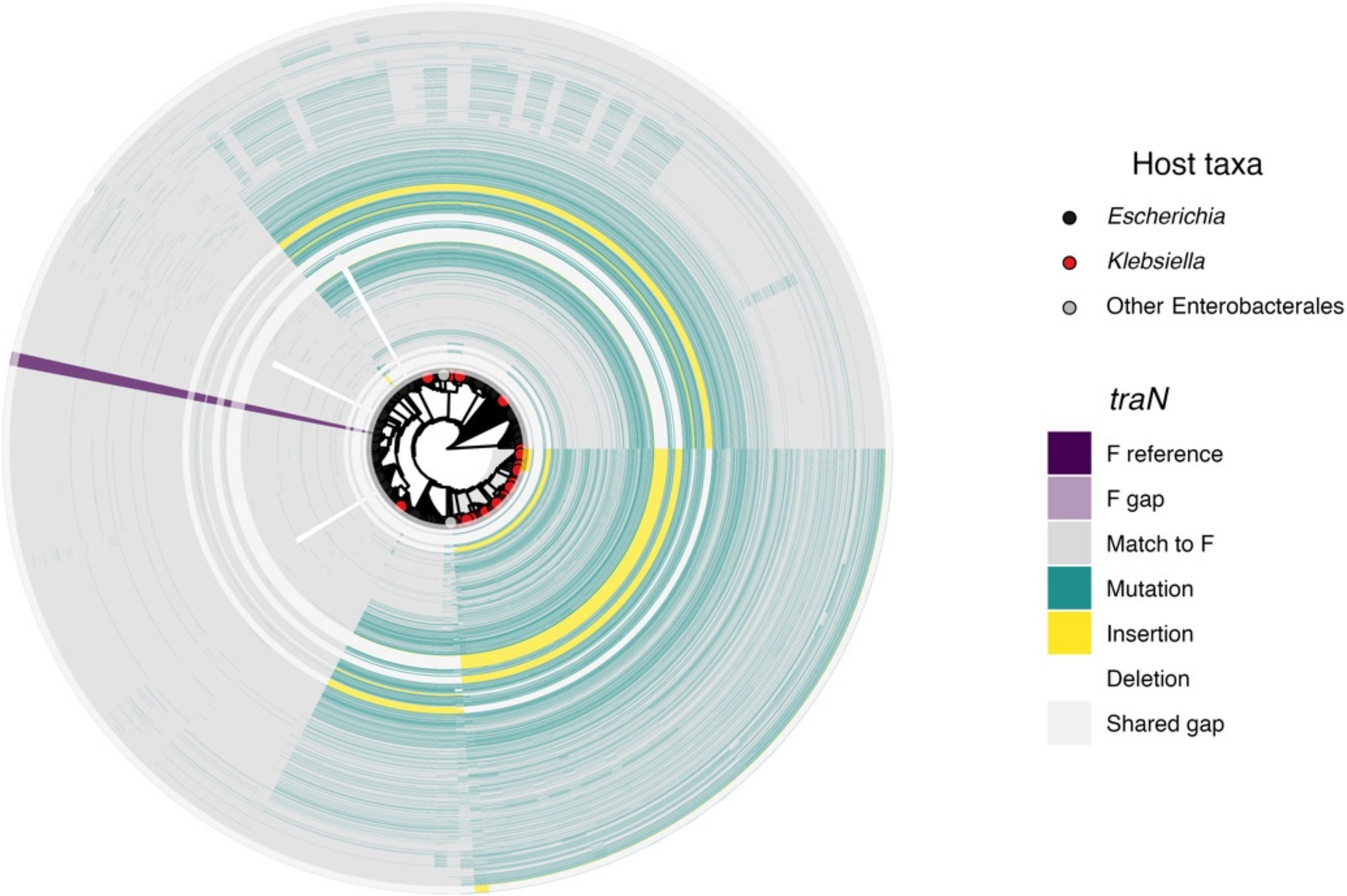

Host taxa
*Escherichia*
*Klebsiella*
Other Enterobacterales
*traN*
F reference
F gap
Match to F
Mutation
Insertion
Deletion
Shared gap

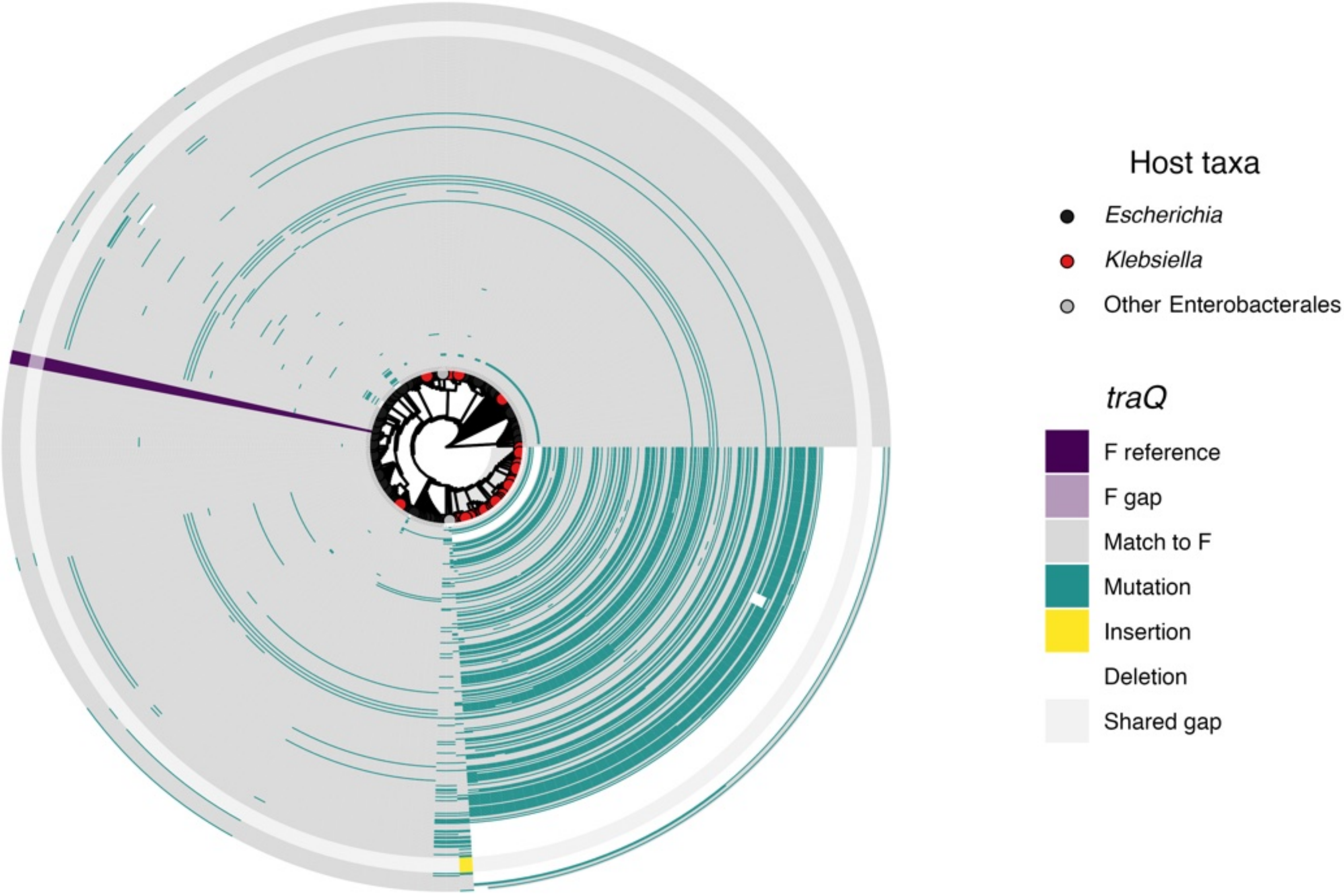

Host taxa
*Escherichia*
*Klebsiella*
Other Enterobacterales
*traQ*
F reference
F gap
Match to F
Mutation
Insertion
Deletion
Shared gap

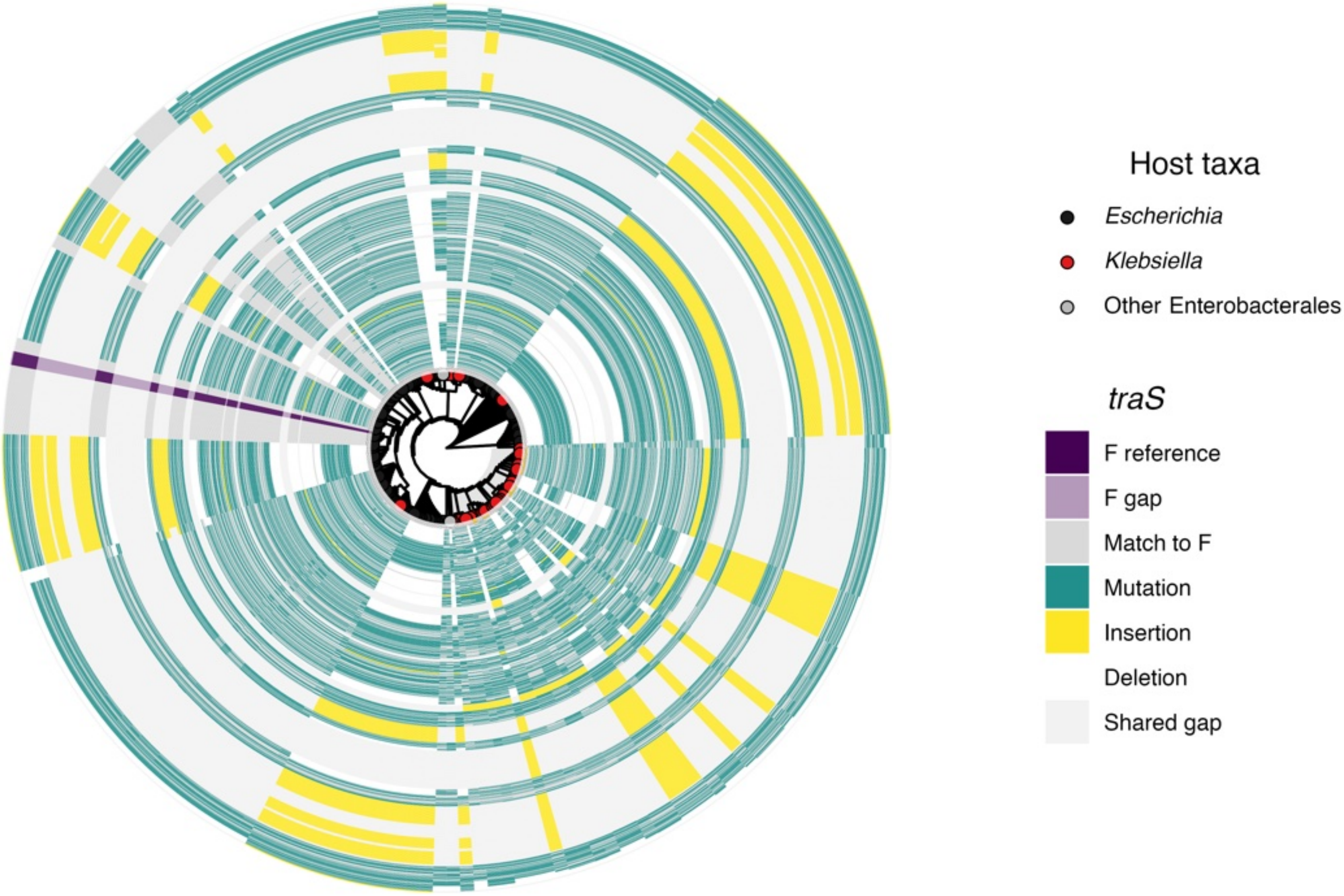

Host taxa
*Escherichia*
*Klebsiella*
Other Enterobacterales
*traS*
F reference
F gap
Match to F
Mutation
Insertion
Deletion
Shared gap

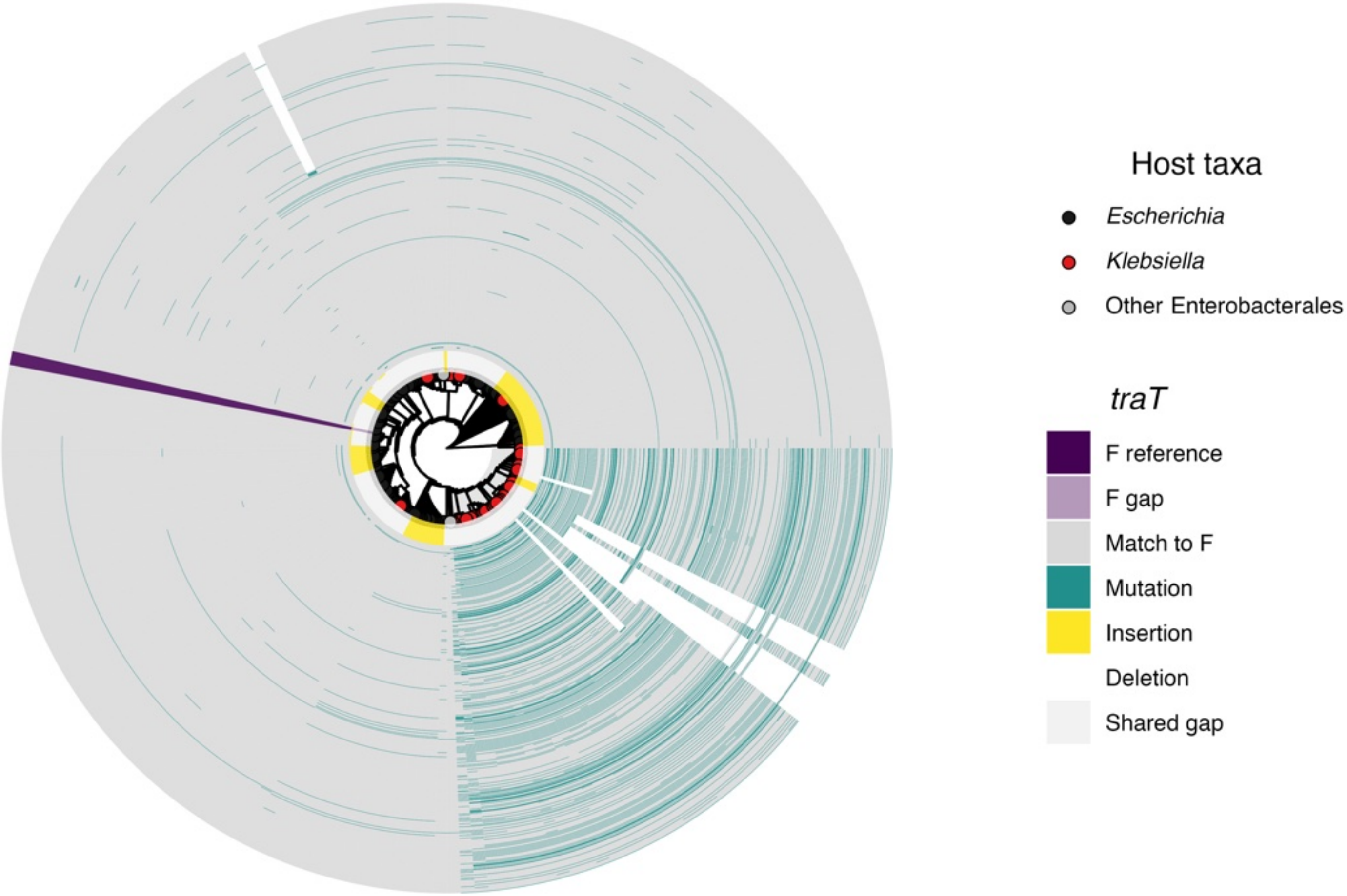


Host taxa
*Escherichia*
*Klebsiella*
Other Enterobacterales
*traT*
F reference
F gap
Match to F
Mutation
Insertion
Deletion
Shared gap

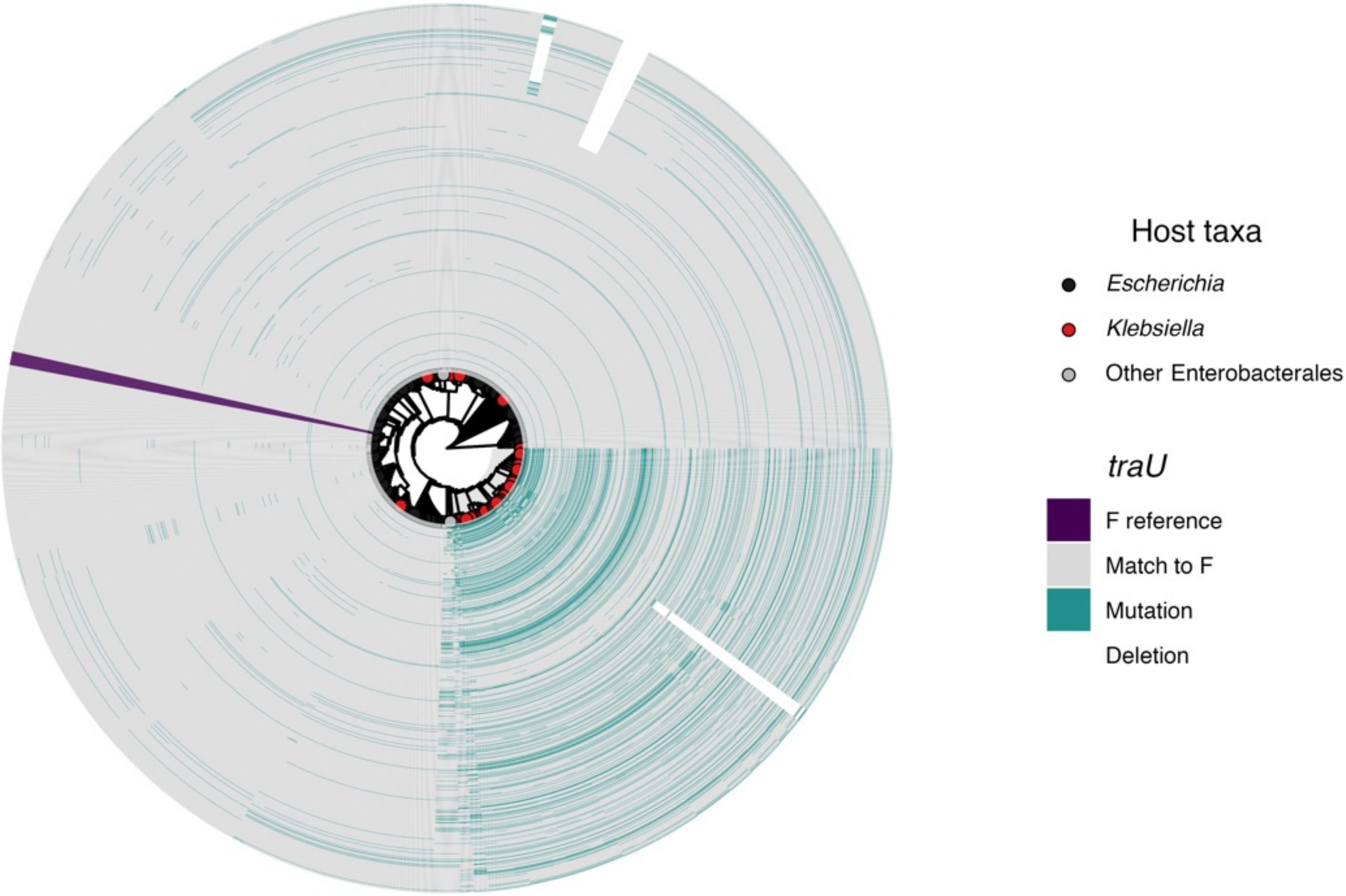

Host taxa
*Escherichia*
*Klebsiella*
Other Enterobacterales
*traU*
F reference
Match to F
Mutation
Deletion

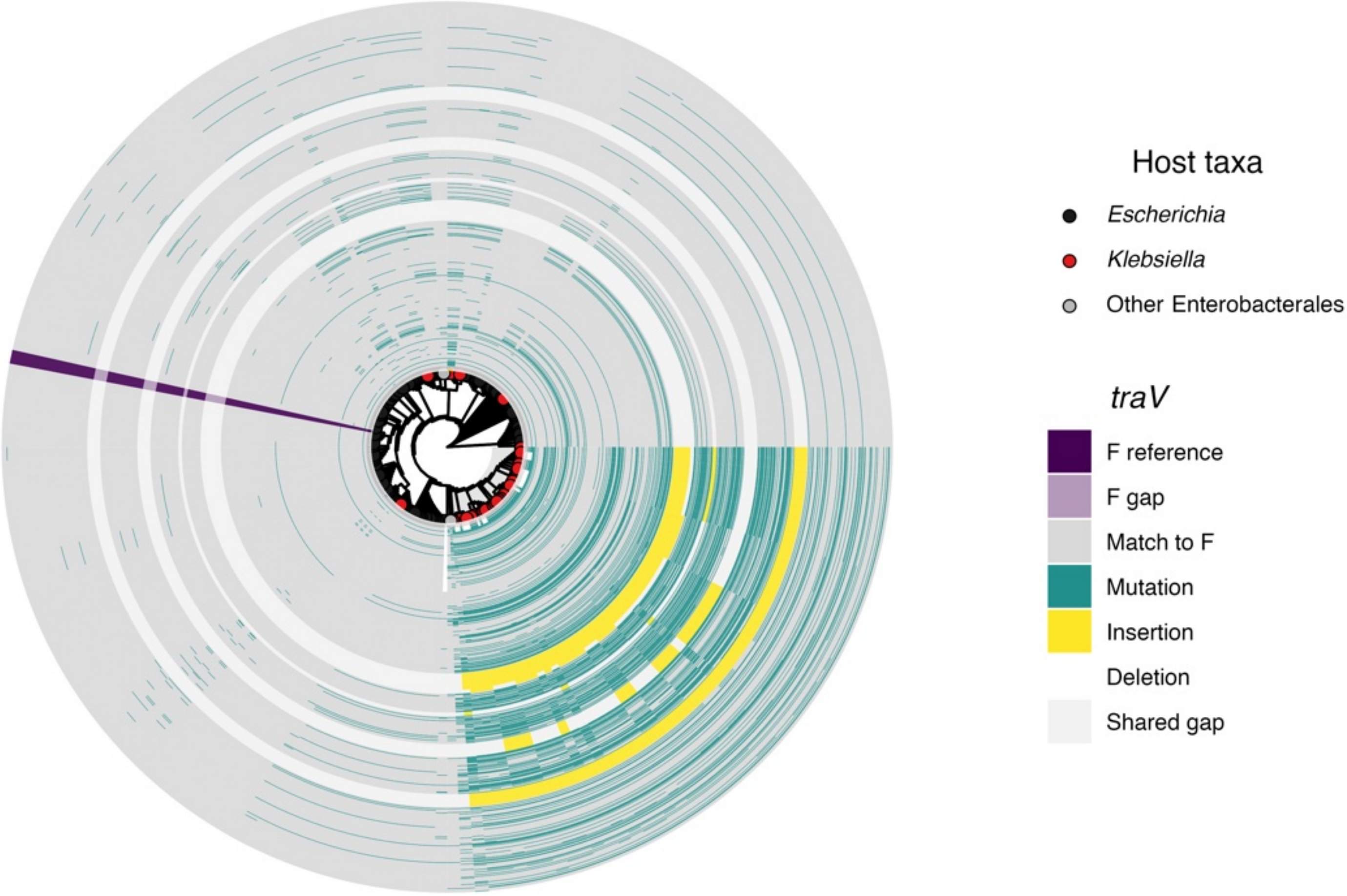

Host taxa
*Escherichia*
*Klebsiella*
Other Enterobacterales
*traV*
F reference
F gap
Match to F
Mutation
Insertion
Deletion
Shared gap

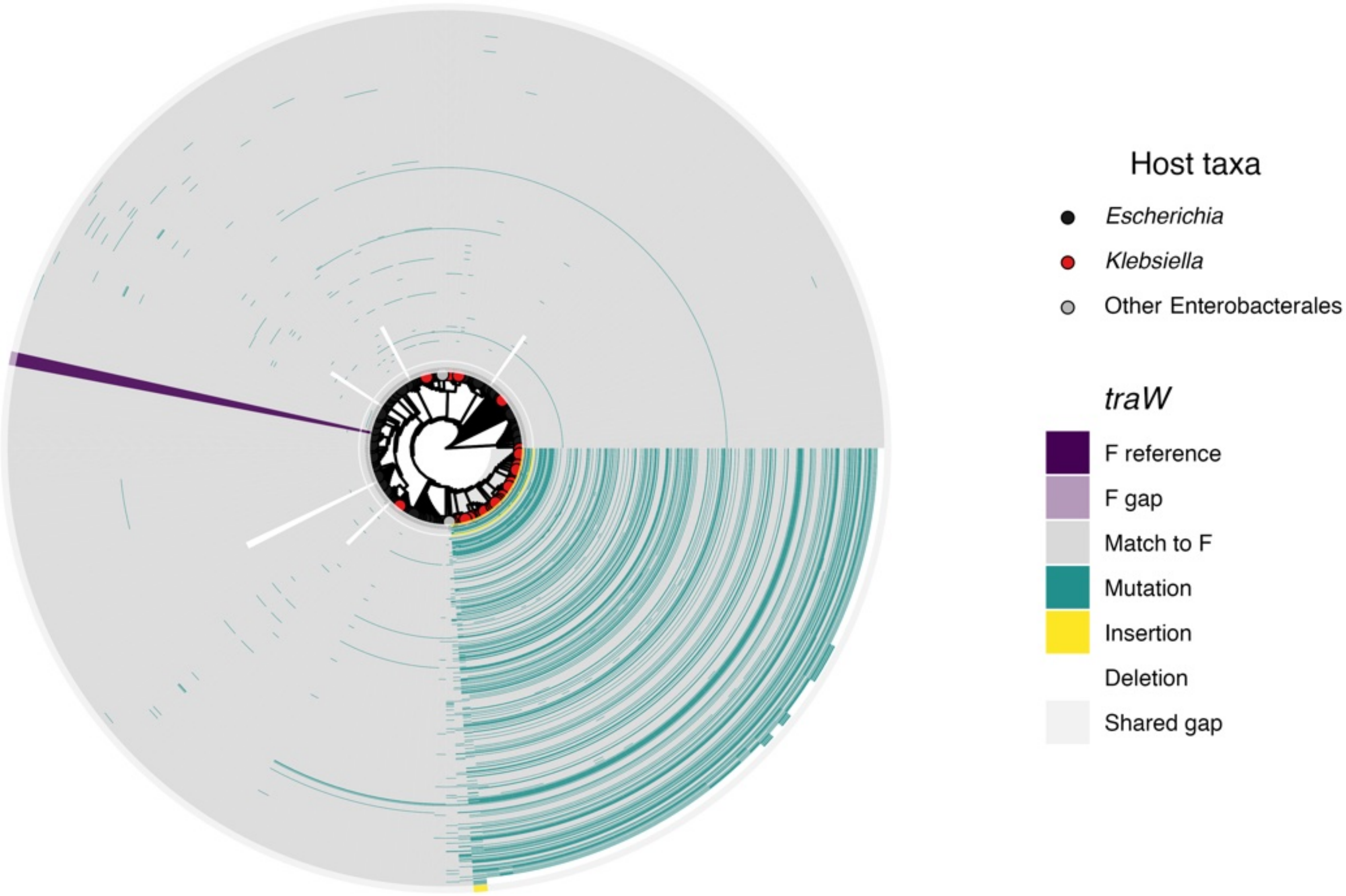

Host taxa
*Escherichia*
*Klebsiella*
Other Enterobacterales
*traW*
F reference
F gap
Match to F
Mutation
Insertion
Deletion
Shared gap

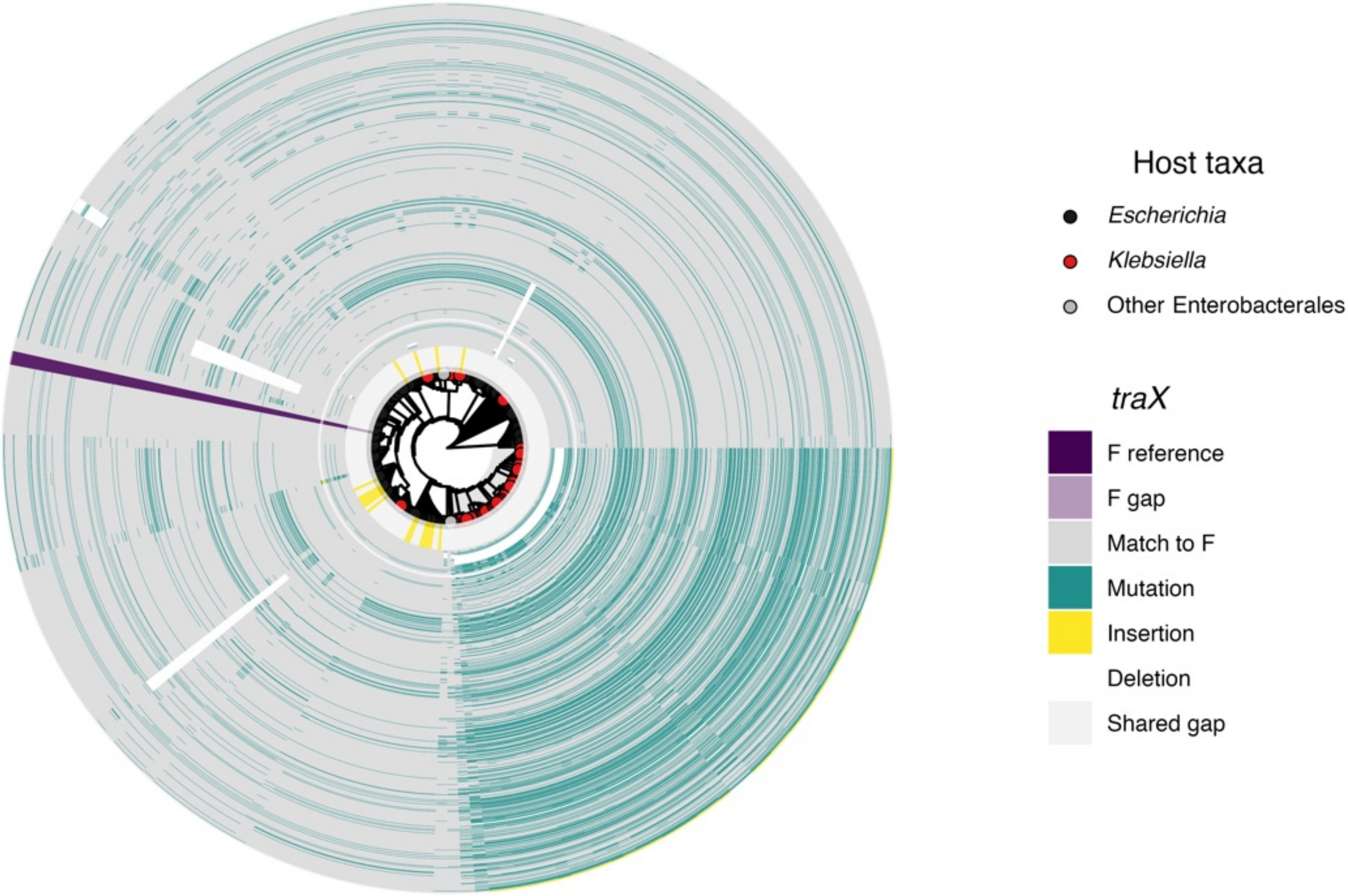

Host taxa
*Escherichia*
*Klebsiella*
Other Enterobacterales
*traX*
F reference
F gap
Match to F
Mutation
Insertion
Deletion
Shared gap

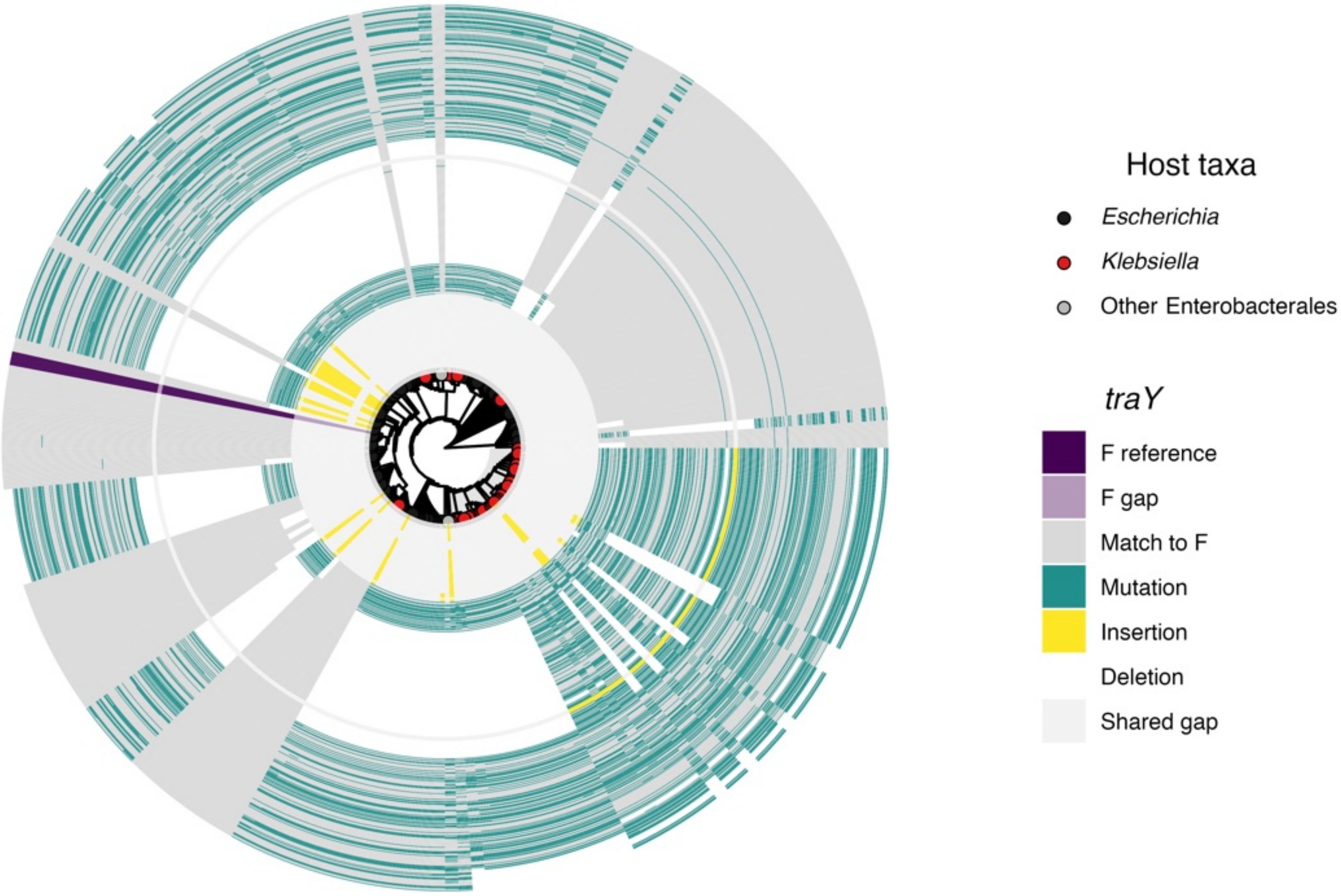

Host taxa
*Escherichia*
*Klebsiella*
Other Enterobacterales
*traY*
F reference
F gap
Match to F
Mutation
Insertion
Deletion
Shared gap

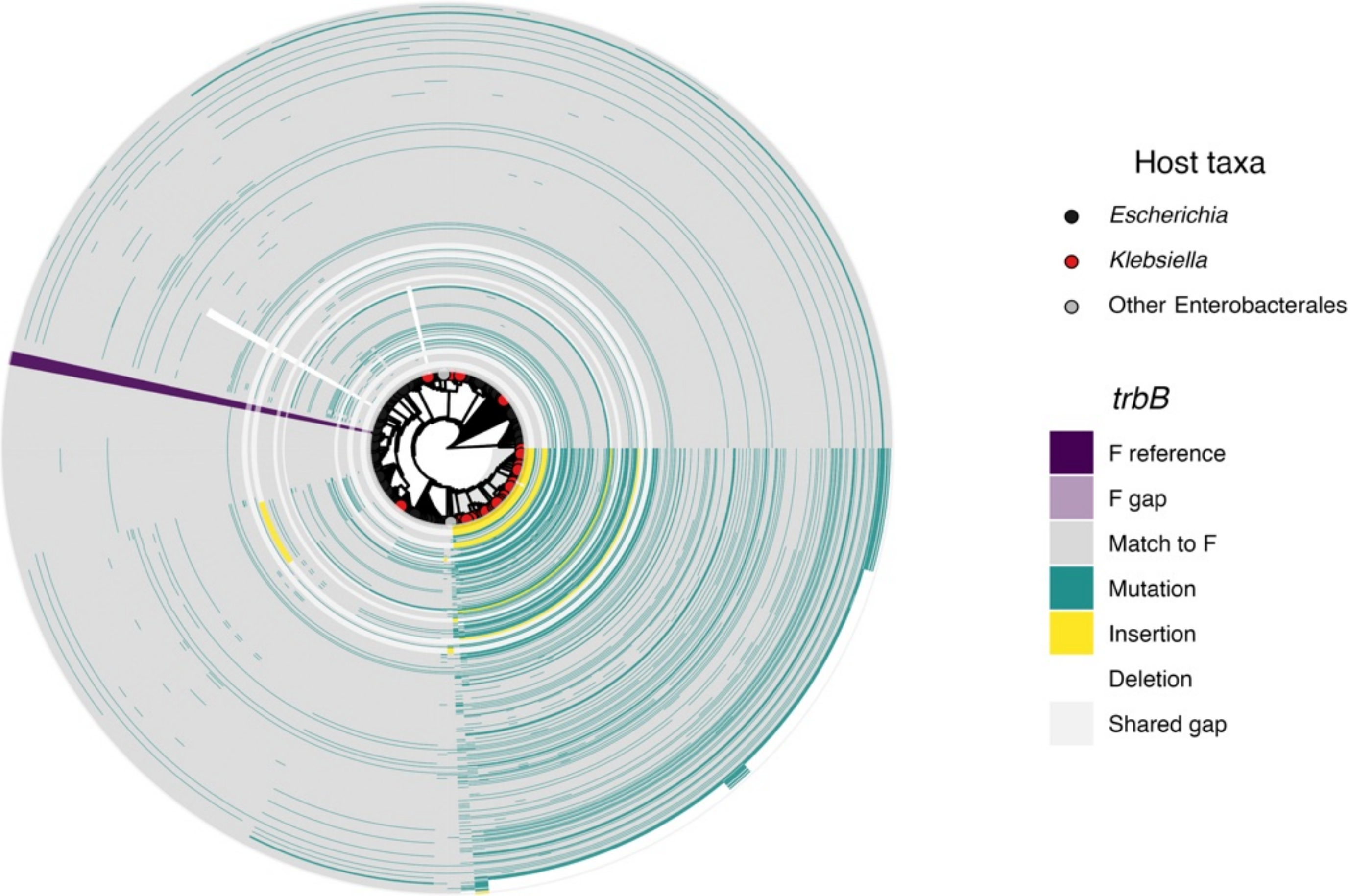

Host taxa
*Escherichia*
*Klebsiella*
Other Enterobacterales
*trbB*
F reference
F gap
Match to F
Mutation
Insertion
Deletion
Shared gap

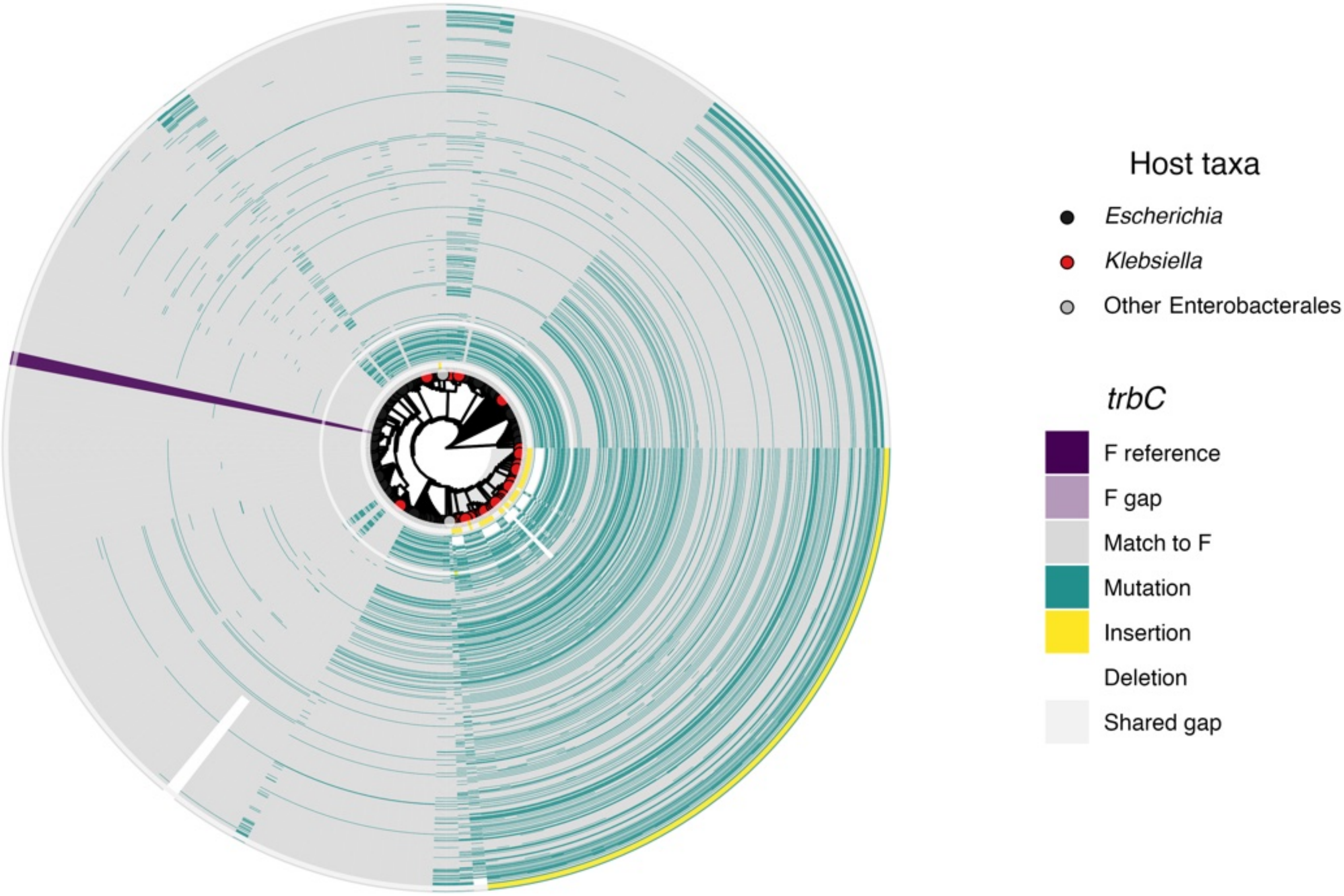

Host taxa
Escherichia
Klebsiella
Other Enterobacterales
trbC
F reference
F gap
Match to F
Mutation
Insertion
Deletion
Shared gap

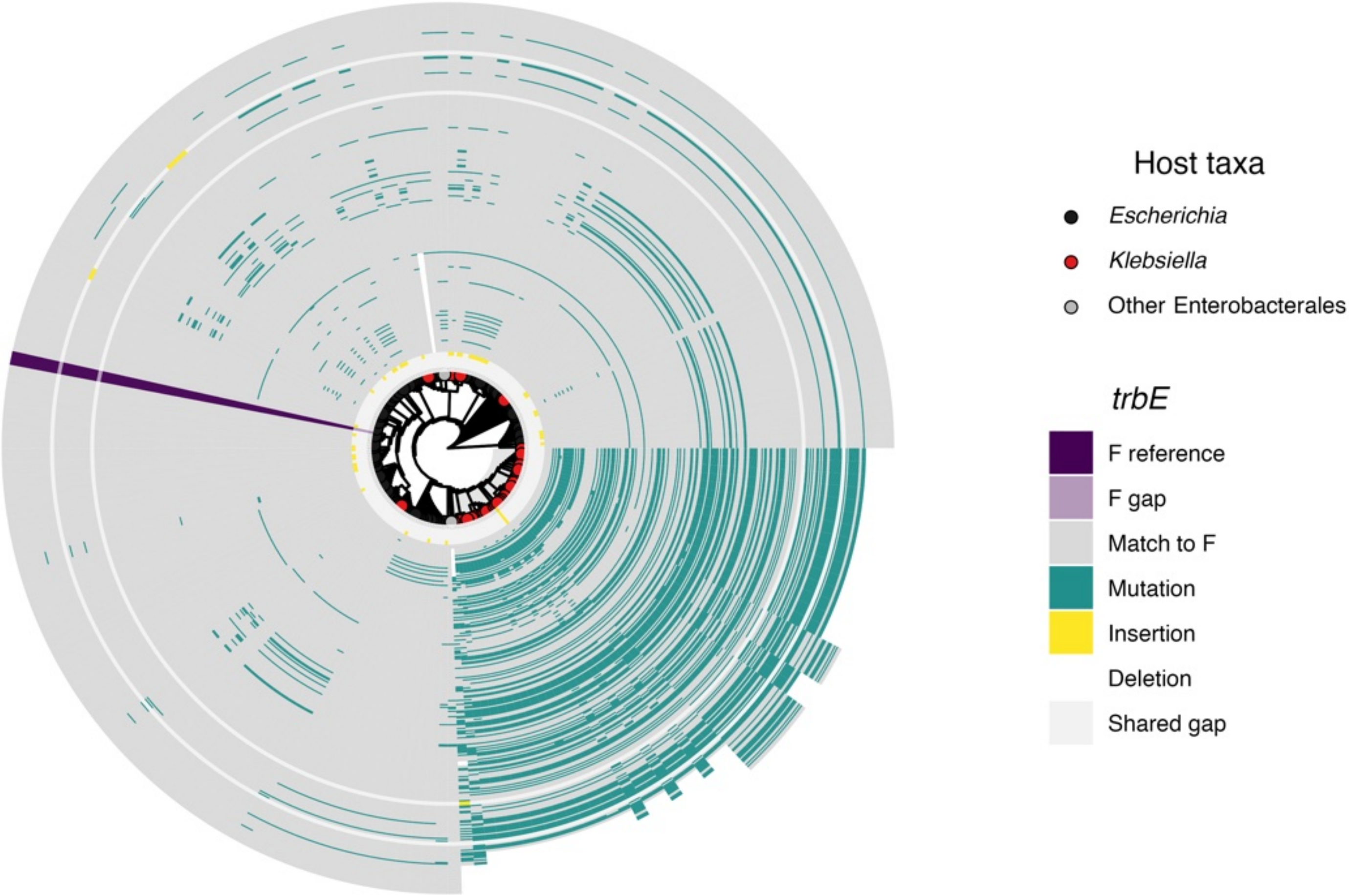

Host taxa
*Escherichia*
*Klebsiella*
Other Enterobacterales
*trbE*
F reference
F gap
Match to F
Mutation
Insertion
Deletion
Shared gap

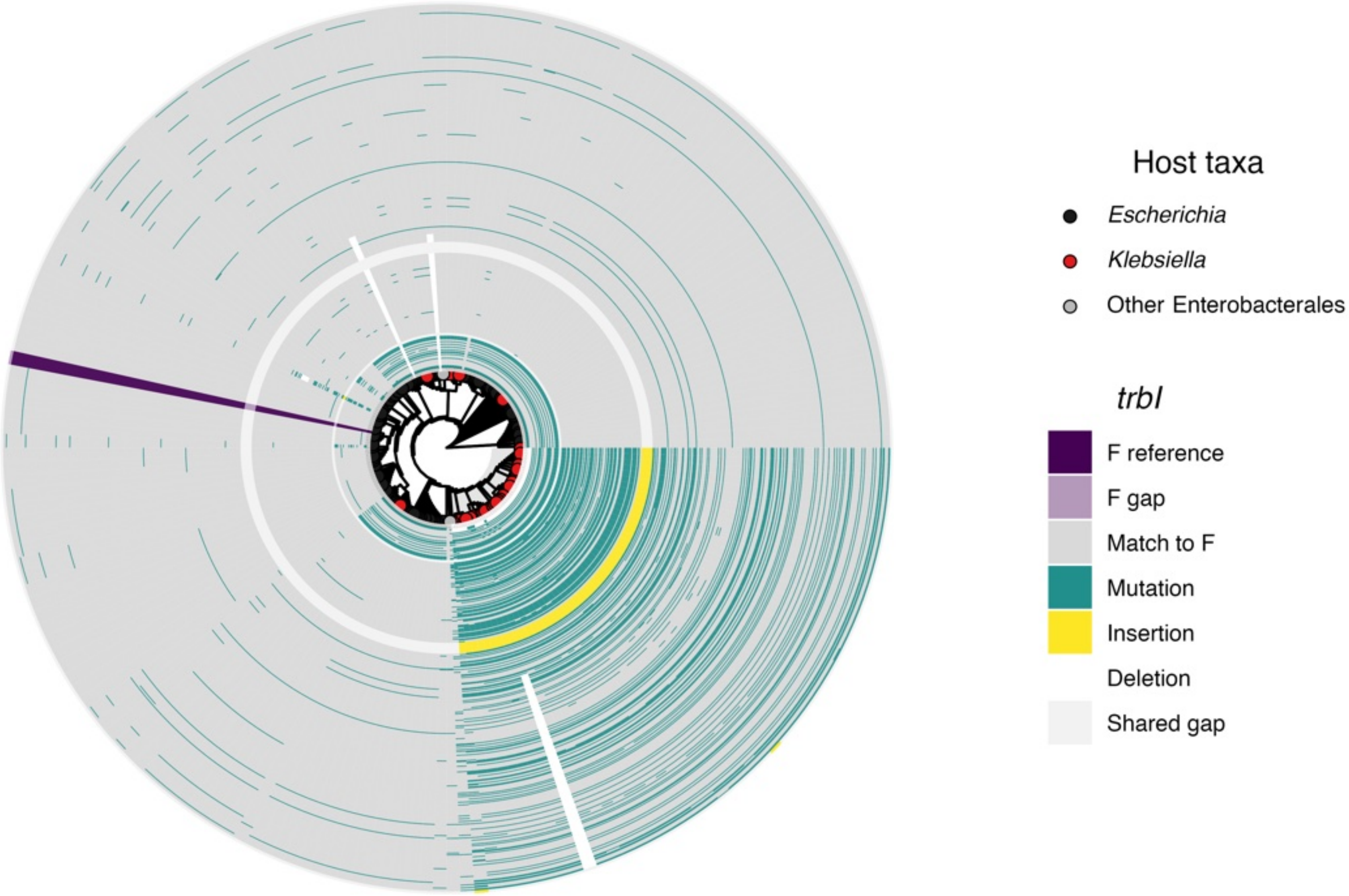

Host taxa
*Escherichia*
*Klebsiella*
Other Enterobacterales
*trbI*
F reference
F gap
Match to F
Mutation
Insertion
Deletion
Shared gap
